# Developmental history generates physical asymmetry in the bacterial cell envelope

**DOI:** 10.64898/2026.12.02.770901

**Authors:** Adrienne M. Brauer, Handuo Shi, Kerwyn Casey Huang, Petra Anne Levin

**Affiliations:** Department of Biology, Washington University in St. Louis, St. Louis, MO, 63130, USA; Department of Bioengineering, Stanford University, Stanford, CA 94305, USA; Department of Microbiology and Immunology, Stanford University School of Medicine, Stanford, CA 94305, USA; Chan Zuckerberg Biohub, San Francisco, CA 94158, USA

## Abstract

Bacteria use their new and old poles as distinct landmarks, yet how symmetrically dividing cells distinguish between them remains unclear. Here, we use periplasmic expansion to reveal spatial differences in the physical state of the *Escherichia coli* cell envelope. Across starvation and antibiotic treatments, the periplasm preferentially expands at regions of newly synthesized envelope, shifting from new poles to nonpolar sites when division is inhibited. Globomycin provides a mechanistic exception: aberrant Lpp crosslinking in treated cells restricts expansion at newly formed poles and redirects it toward old poles. We identify the enterobacterial common antigen (ECA), likely its diacylglycerol-phosphate-linked form, as a molecular determinant of this age-dependent spatial organization. Loss of ECA disrupts the relationship between envelope age and expansion localization, revealing a role for ECA in envelope maturation. Together, these findings establish periplasmic expansion as a readout of local envelope state and demonstrate that developmental history generates physical asymmetry within the bacterial cell envelope.

## Introduction

Bacterial cells are often treated as simple geometric objects, yet their shapes encode developmental history^1,2^. While this relationship is well established in species with conspicuous polarity and developmental cycles such as *Caulobacter crescentus*, *Escherichia coli* and other bacteria that grow through dispersed cell-wall insertion^3–5^ divide into daughter cells that are generally considered morphologically equivalent. Nevertheless, these daughter cells inherit poles of different ages. Cell division involves a burst of envelope synthesis occurring over approximately one-tenth the time required for cells to double in length^6,7^. As a result, the bacterial envelope contains a spatial distribution of material of different ages: the newly formed pole consists largely of recently synthesized material, the cell cylinder contains a mixture of new and old material, and the old pole can persist for generations without substantial cell-wall or lipopolysaccharide (LPS) incorporation^4,8–10^. This spatial organization provides a potential basis for cellular asymmetry.

*E. coli* cell poles serve as hubs for numerous envelope-associated factors, including flagella^11,12^, putative anterograde lipid transporters^13^, the osmolyte transporter ProP^14^, and methyl-accepting chemotaxis proteins^15,16^. More importantly, the two poles can acquire distinct molecular identities that reflect their developmental histories. Outer membrane proteins including AcrB^17^ and BtuB^18^, as well as LPS^8^, exhibit age-dependent segregation. The *Shigella flexneri* outer membrane protein IcsA, which promotes actin polymerization during intracellular motility, preferentially localizes to the old pole both in its native context and when heterologously expressed in *E. coli*^19^. Thus, despite morphologically symmetric division, pole age can encode spatial information within the envelope. How this molecular asymmetry is established, and whether it corresponds to differences in the physical state of the envelope, remain unclear.

The Gram-negative cell envelope is a multilayered structure whose composition determines its mechanical^22–25^ and physiological^26–28^ properties. The inner membrane, peptidoglycan cell wall, and outer membrane are physically and functionally coupled through β-barrel proteins^29,30^, lipoproteins^31,32^, and envelope-spanning complexes^33,34^. Changes in LPS structure^22^, outer membrane protein composition^22,35–37^, phospholipid trafficking^38,39^, or peptidoglycan-outer membrane attachment^23^ can alter envelope stiffness, permeability^40^, and resistance to mechanical stress^41^. Spatial differences in envelope composition could therefore translate molecular polarity into local differences in physical behavior. However, directly measuring local envelope properties in living bacterial cells remains challenging, leaving this possibility largely unexplored.

Periplasmic expansion provides a visible readout of local envelope behavior in response to physiological perturbations. During periplasmic expansion, the inner membrane and cytoplasm withdraw from the outer membrane and cell wall, producing an expanded periplasmic region^42^. This phenomenon has been observed across diverse bacterial species and stress conditions, with expansion occurring preferentially at a single cell pole under some conditions and at nonpolar sites under others^43^. In prior work, we found that periplasmic expansion following sudden starvation of *E. coli* occurs preferentially at the newly formed pole^42^. Similarly, images of *Pseudomonas fluorescens* following hyperosmotic shock suggest preferential expansion near recent sites of septation^44^. Together, these observations raise the possibility that the spatial localization of periplasmic expansion reflects underlying differences in envelope organization associated with developmental history, rather than simply the nature of the perturbation.

Here, we leverage periplasmic expansion to determine whether the *E. coli* envelope contains spatially distinct physical states that reflect its developmental history. We compare expansion induced by ciprofloxacin and mitomycin C, DNA-damaging agents that lead to turgor loss; globomycin, which disrupts lipoprotein maturation and causes unequal expansion of the inner and outer membranes through aberrant Lpp crosslinking; and sudden starvation, which induces rapid water efflux^43^. Despite their distinct mechanisms, these perturbations reveal that the localization of periplasmic expansion is strongly influenced by envelope developmental history, although the preferred sites differ between treatments. We find that inhibiting division shifts expansion from newly formed poles toward nonpolar regions, while globomycin reverses the usual new-pole preference, demonstrating that local envelope architecture can override age-dependent patterns of expansion. Genetic analyses implicate enterobacterial common antigen (ECA), most likely its diacylglycerol-phosphate (DAG-P)-linked form, in the age-dependent organization of the envelope. Together, these findings reveal that envelope maturation generates spatial differences in physical behavior that may provide a mechanism for establishing bacterial polarity.

## Results

### Periplasmic expansion reveals spatial differences in envelope state

We induced periplasmic expansion using four perturbations: sudden starvation, ciprofloxacin treatment, and globomycin treatment, which predominantly induce polar expansion, and mitomycin C treatment, which primarily induces nonpolar expansion, typified by small invaginations of the inner membrane along the cell length. To distinguish new and old poles, we pulse-labeled the outer membrane with fluorescent wheat germ agglutinin (WGA), chased cells in label-free medium, allowed approximately one cell division, and then induced periplasmic expansion^42^. Expansion was categorized as occurring at the new pole, old pole, or nonpolar sites, with multiple categories possible within the same cell.

The localization of periplasmic expansion differed markedly among perturbations (**Fig. 1, Supplementary Table 1**). As previously reported, sudden starvation predominantly induced expansion exclusively at the newly formed pole (90%)^42^. Ciprofloxacin produced a similar bias, with 77% of cells exhibiting expansion exclusively at the new pole. By contrast, 90% of globomycin-treated cells exhibited expansion exclusively at the old pole. Mitomycin C predominantly induced nonpolar expansion, although cells exhibiting polar expansion, either alone or in combination with nonpolar expansion, showed a modest preference for the new pole (19%) over the old pole (12%). Thus, different perturbations reveal distinct patterns of periplasmic expansion, providing a means to investigate how local envelope organization influences expansion competence.

**Figure 1:**
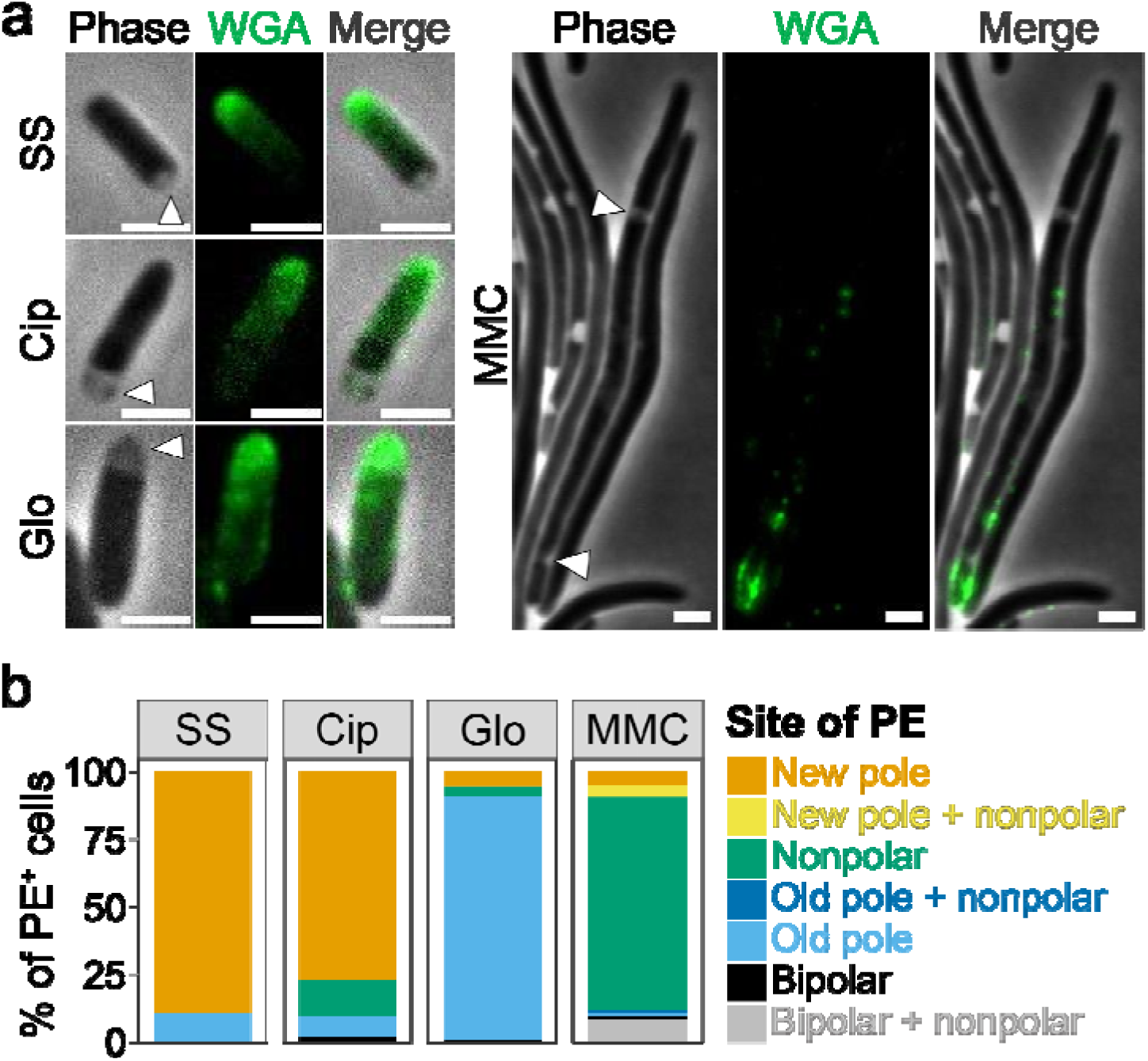
Localization of periplasmic expansion varies among stress conditions. Cells were pulse-chase labeled with fluorescent WGA to distinguish new and old poles before induction of periplasmic expansion by sudden starvation (SS), ciprofloxacin (Cip), globomycin (Glo), or mitomycin C (MMC). **a**, Representative phase-contrast and fluorescence images showing WGA labeling of the inherited old pole. White arrowheads indicate sites of periplasmic expansion. Scale bar, 2 µm. **b**, Mean percentage of cells exhibiting each indicated pattern of periplasmic expansion, calculated relative to all cells exhibiting periplasmic expansion (PE^+^). Sudden starvation and ciprofloxacin preferentially induce expansion at the new pole, globomycin favors the old pole, and mitomycin C predominantly induces nonpolar expansion.

### Spatially constrained Lpp crosslinking restricts periplasmic expansion at newly formed poles

Globomycin alters envelope ultrastructure by inhibiting processing of the abundant lipoprotein Lpp, trapping the immature prolipoprotein in the inner membrane where it becomes aberrantly crosslinked to peptidoglycan by L,D-transpeptidases (**Fig. S1a**). This aberrant crosslinking prevents inner membrane expansion from keeping pace with the outer membrane in growing cells, resulting in periplasmic expansion^43^. Such crosslinks would locally couple the inner membrane to the cell wall, potentially restricting membrane separation at sites where they form. The striking old-pole bias of globomycin-induced periplasmic expansion suggested that recently synthesized septal envelope is particularly susceptible to aberrant Lpp crosslinking, rendering new poles refractory to periplasmic expansion.

If newly formed poles are refractory to globomycin-induced expansion because they inherit recently synthesized septal envelope, preventing septation should allow existing poles to mature without generating new septal envelope. To test this model, we inhibited division with cephalexin before and during globomycin treatment, preventing formation of new septa while allowing continued cell elongation. Pretreatment for 60 min (∼2.5 generations) with 7 µg/mL cephalexin (∼0.5X MIC at neutral pH^45^) increased cell length approximately threefold without itself inducing periplasmic expansion (**Fig. S1b,c**).

Preventing division dramatically altered the spatial pattern of globomycin-induced periplasmic expansion. Cephalexin pretreatment produced an eightfold increase in expansion at the new pole, either alone or in combination with other sites, with new-pole expansion observed in 48% of cells (**Fig. 2a,b, Supplementary Table 2**). Expansion at the old pole was reduced but not eliminated, remaining detectable in 35% of cells. Even more strikingly, division inhibition shifted expansion toward the lateral envelope: nonpolar expansion occurred in 60% of cells, a 16-fold increase relative to globomycin treatment alone. The combination of globomycin and cephalexin also caused substantial cell death (**Fig. S1d**), indicating that the envelope is particularly compromised under these conditions.

**Figure 2:**
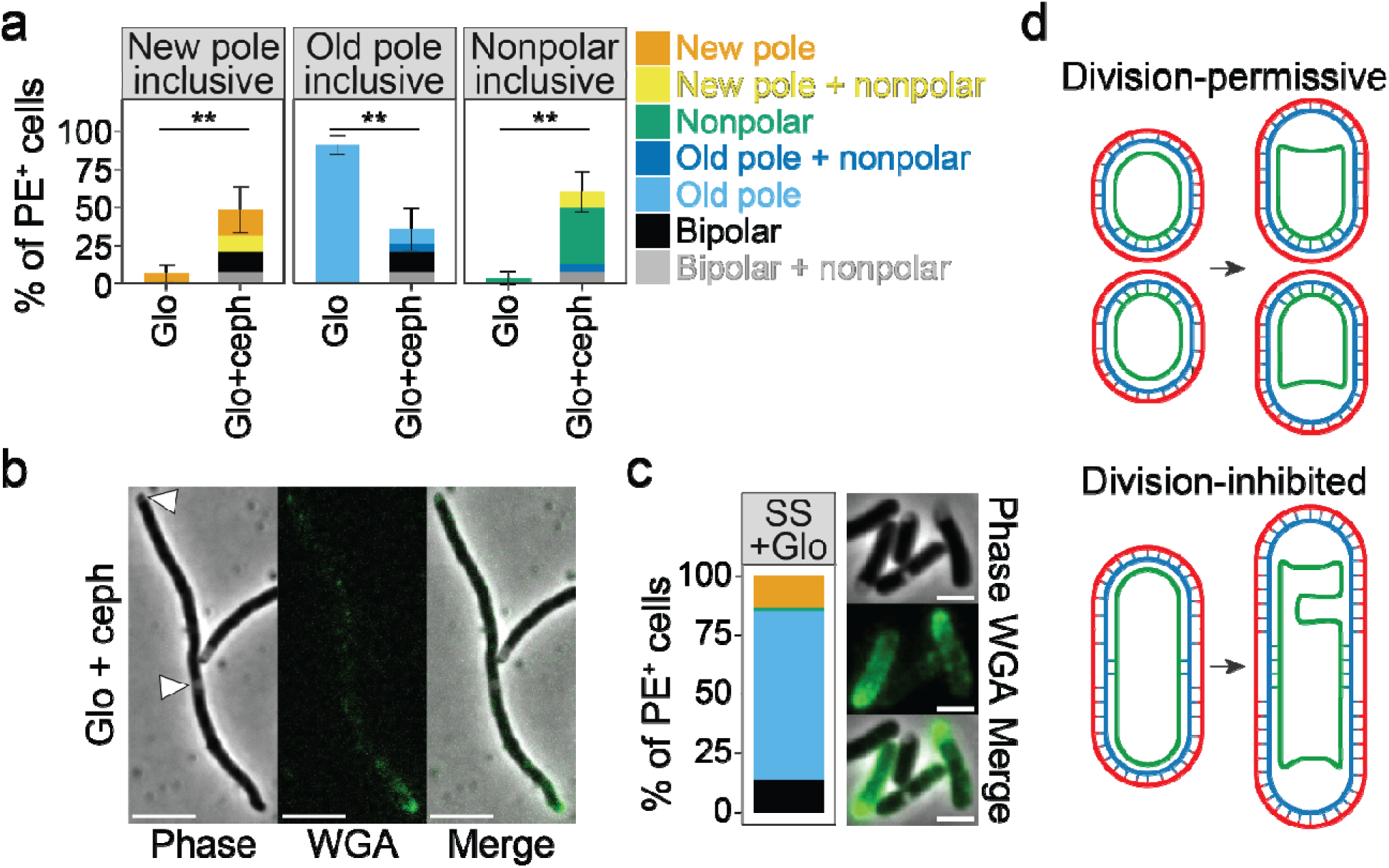
**Division-dependent Lpp crosslinking restricts periplasmic expansion at newly formed poles. a-b**, Cells were pulse-chase labeled with fluorescent WGA, pretreated with cephalexin, and imaged following exposure to globomycin and cephalexin on agarose pads. **a,** Percentage of cells exhibiting periplasmic expansion at the indicated positions following globomycin treatment with or without cephalexin treatment, plotted as mean ± SD. Categories are inclusive of cells exhibiting expansion at additional sites; percentages are calculated relative to all cells exhibiting periplasmic expansion (PE^+^). Statistical comparisons between globomycin alone (Glo) and globomycin plus cephalexin (Glo+ceph) were performed using a Welch’s t-test: **, *p*<0.01. **b**, A phase-contrast image of a cell treated with globomycin and cephalexin. White arrowheads indicate sites of periplasmic expansion. Scale bar, 5 µm. **c**, Cells were pulse-chase labeled with fluorescent WGA, pretreated with globomycin for 5 minutes, and imaged immediately following exposure to sudden starvation. Bar graphs display the mean ± SD percentage of cells exhibiting periplasmic expansion at the indicated positions (left), as defined by the legend in panel (**a**). Phase and epifluorescence images display sites of periplasmic expansion at old cell poles (right). Scale bar, 2 µm. **d,** Proposed model for the spatial effects of aberrant Lpp crosslinking during globomycin treatment. Under division-permissive conditions, crosslinking associated with newly synthesized septal envelope is proposed to restrict membrane separation at the new pole (top). When division is inhibited, crosslinking is instead proposed to occur along the lateral envelope, permitting expansion at existing poles (bottom).

In further support of Lpp crosslinking restricting membrane separation at newly synthesized envelope, a brief 5-minute globomycin pretreatment shifted starvation-induced periplasmic expansion to the old cell pole in 71% of cells (**Fig. 2c, Supplementary Table 3**). Because sudden starvation induces periplasmic expansion and cessation of growth within 10 minutes^42,43^, while globomycin requires ∼30 minutes of growth for expansion to become visible^43^, expansion in this case must reflect that of starvation rather than globomycin. Therefore, aberrant Lpp crosslinking is sufficient to impede the preference for the new pole in other stress conditions.

Together, these data support a model in which aberrant Lpp crosslinking preferentially restricts membrane separation in recently synthesized septal envelope (**Fig. 2d**). Our data suggest that preventing septation allows existing poles to mature and restricts the sites of aberrant Lpp crosslinking away from the poles. This redistribution of membrane-cell wall coupling could explain the increased frequency of expansion at both poles and at nonpolar sites following cephalexin treatment. Thus, local modification of envelope architecture can override the normal relationship between developmental history and expansion localization, suggesting that expansion competence reflects the properties of the local envelope rather than polar identity alone.

### Envelope age determines local periplasmic expansion competence

If envelope maturation determines local periplasmic expansion competence, the relationship between envelope age and expansion localization should extend beyond globomycin treatment. This model could explain the strong new-pole bias of periplasmic expansion following sudden starvation or ciprofloxacin treatment, as well as the predominantly nonpolar expansion observed in mitomycin C-induced filaments (**Fig. 1**). In the latter case, division inhibition allows the poles to age while new envelope material continues to be incorporated along the cell cylinder, potentially shifting expansion competence toward younger lateral regions.

To test this prediction, we inhibited division with cephalexin before inducing periplasmic expansion by sudden starvation or ciprofloxacin treatment. If maturation reduces local expansion competence, aging the existing poles while permitting continued lateral envelope synthesis should shift expansion away from the poles and toward the cell cylinder.

Consistent with this prediction, cephalexin pretreatment dramatically reduced the frequency of new-pole periplasmic expansion, either alone or in combination with other expansion sites, by 94% in starved cells and 78% in ciprofloxacin-treated cells (**Fig. 3a,b; Supplementary Table 4**). Instead, 97% of starved cells and 100% of ciprofloxacin-treated cells exhibited nonpolar expansion, suggesting that the cell poles had become less susceptible to membrane separation while the cell cylinder had become more susceptible to membrane separation.

**Figure 3:**
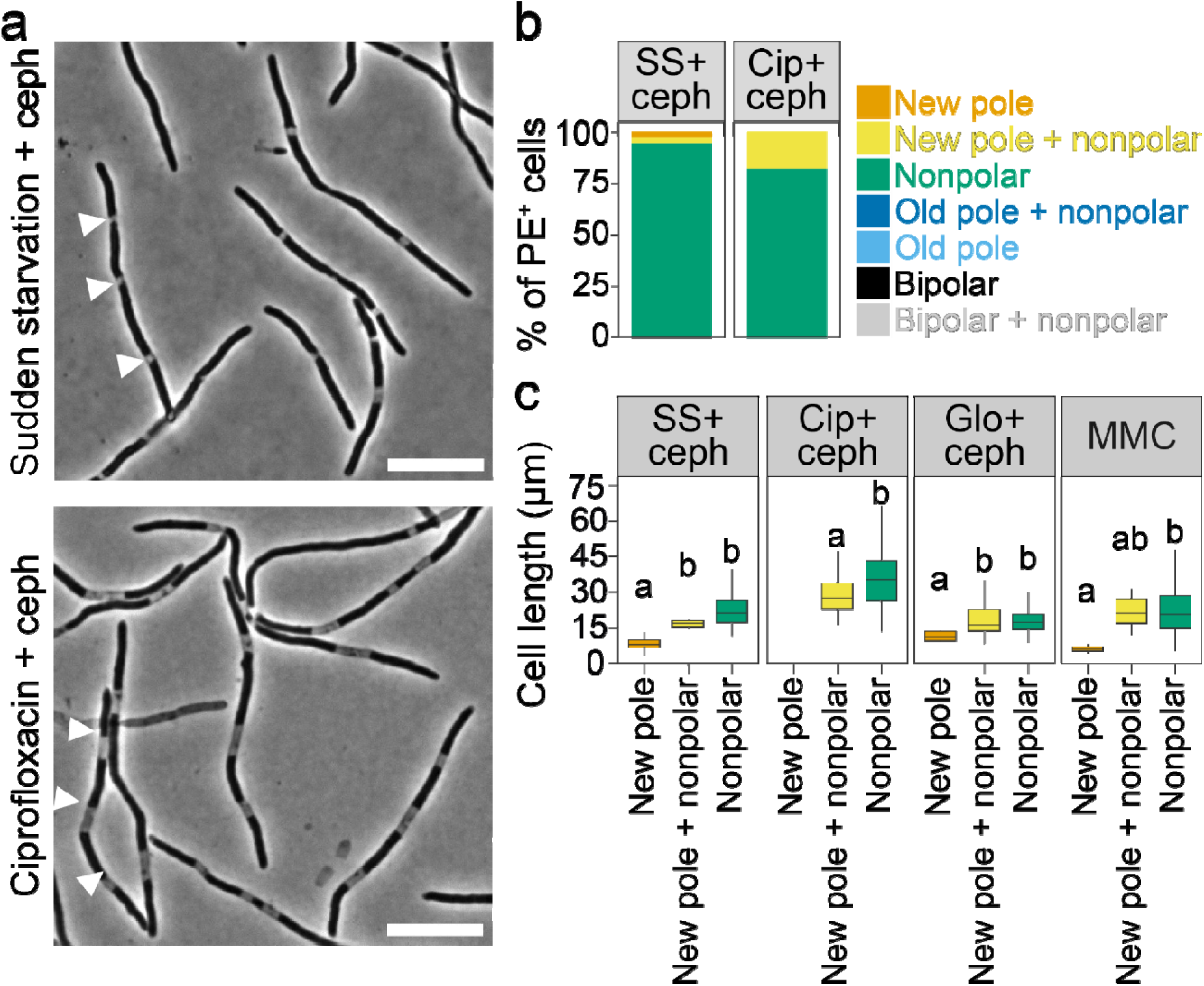
Envelope age determines local periplasmic expansion competence. **a**, Representative phase-contrast images of cells pretreated with cephalexin (ceph) and subjected to sudden starvation or ciprofloxacin treatment, with cephalexin maintained throughout imaging. Cells were pulse-chase labeled with fluorescent WGA to distinguish new and old poles. White arrowheads indicate sites of periplasmic expansion (PE) in representative cells. Scale bar, 10 µm. **b**, Mean percentage of PE-positive (PE^+^) cells exhibiting each indicated localization pattern following cephalexin pretreatment and sudden starvation (SS+ceph) or ciprofloxacin treatment (Cip+ceph). Division inhibition shifts expansion predominantly away from polar and towards nonpolar regions under both conditions. **c**, Cell length distributions for cells exhibiting exclusively new-pole, exclusively nonpolar, or new pole and nonpolar expansion following sudden starvation plus cephalexin, ciprofloxacin plus cephalexin, globomycin plus cephalexin, or mitomycin C treatment. Measurements were obtained from cells analyzed in Fig. 3a**,b** (sudden starvation and ciprofloxacin), Fig. 2a (globomycin), and Fig. 1a (mitomycin C). Boxes indicate the interquartile range (IQR) and median; whiskers extend to 1.5× IQR. Pairwise differences between cell types within each condition were evaluated using linear mixed-effects models with biological replicate treated as a blocking/random effect, followed by Tukey’s post-hoc test (adjusted α = 0.05). Different letters indicate statistically significant differences (*p* < 0.05). Cells exhibiting nonpolar expansion are longer than those exhibiting new-pole expansion, consistent with an age-dependent redistribution of expansion competence.

Within cephalexin-treated populations, cell length provided an additional proxy for time elapsed since division was inhibited. Starved cells exhibiting nonpolar expansion were significantly longer than cells exhibiting polar expansion, while cells exhibiting expansion at both sites were of an intermediate length (**Fig. 3c**). Similarly, cells exclusively exhibiting nonpolar expansion were significantly longer than cells exhibiting both new pole and nonpolar expansion following ciprofloxacin treatment. The same association between increased cell length and nonpolar expansion was observed following cephalexin plus globomycin treatment and in mitomycin C-induced filaments. Together, these findings support a model in which local envelope maturation reduces polar expansion competence, shifting the preferred site of membrane separation toward the lateral envelope when division is inhibited.

### ECA couples envelope age to periplasmic expansion competence

Our results suggest that newly synthesized envelope progressively matures into a state that is less competent for periplasmic expansion. We therefore sought molecular components that contribute to this age-dependent transition. We focused on the enterobacterial common antigen (ECA), a conserved enterobacterial glycan present in three forms: an LPS-linked surface form (ECA_LPS_), a DAG-P-linked form (ECA_PG_), and a soluble cyclic periplasmic form (ECA_CYC_)^47^ (**Fig. 4a**). ECA consists of repeating units of the *N*-acetylated amino sugars *N-*acetyl-D-glucosamine (GlcNAc), *N-*acetyl-D-mannosaminuronic acid (ManNAcA), and 4-acetamido-4,6-dideoxy-D-galactose (Fuc4NAc).

**Figure 4:**
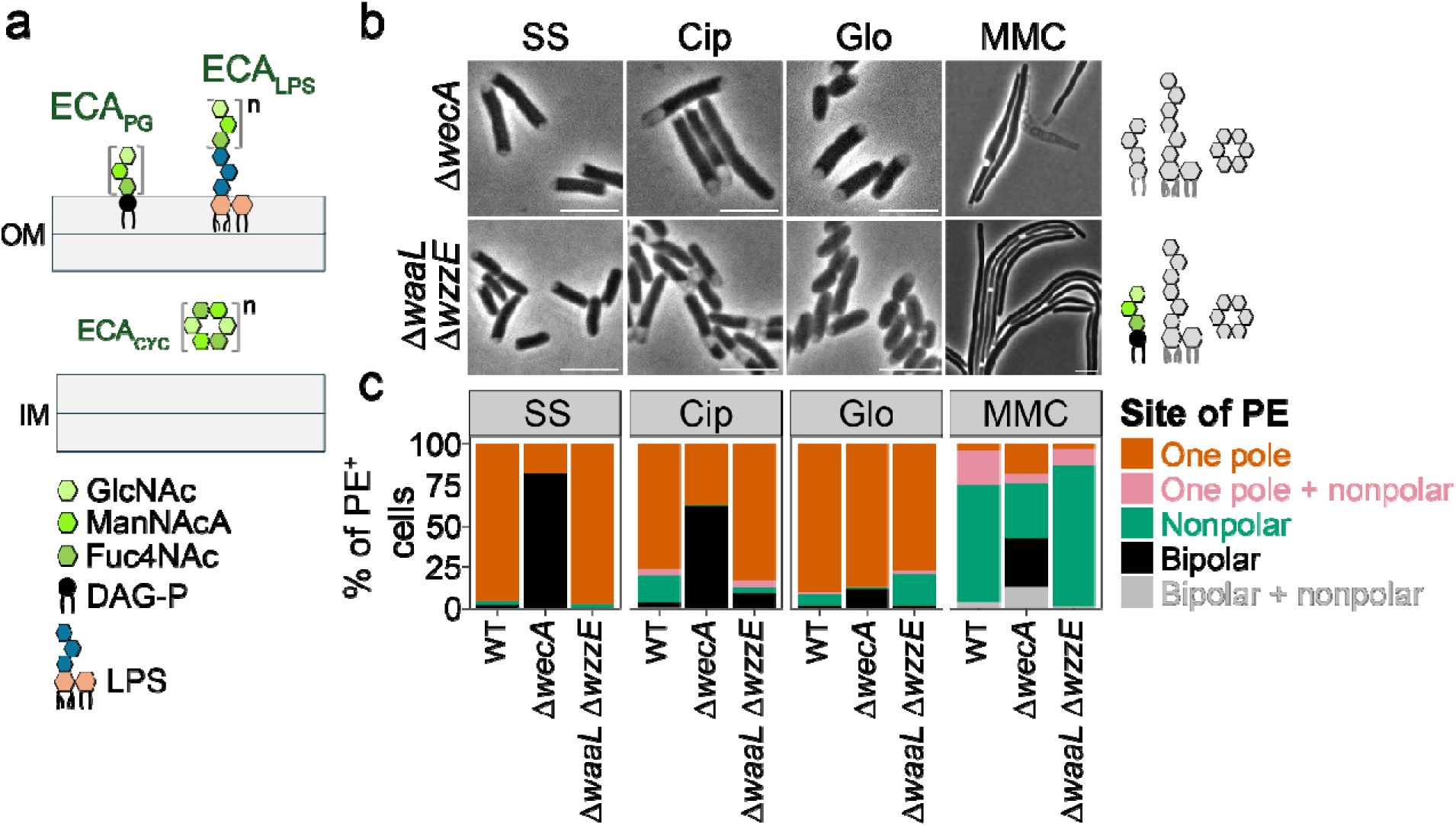
ECA couples envelope age to periplasmic expansion competence. **a**, Schematic of the three forms of ECA and their subcellular localization. GlcNAc, *N-*acetyl-d-glucosamine; ManNAcA, *N-*acetyl-d-mannosaminuronic acid; Fuc4NAc, 4-acetamido-4,6-dideoxy-d-galactose; DAG-P, diacylglycerol-phosphate; OM, outer membrane; IM, inner membrane. **b**, Representative phase-contrast images of ECA biosynthesis mutants subjected to sudden starvation (SS), ciprofloxacin (Cip), globomycin (Glo), or mitomycin C (MMC) treatment to induce periplasmic expansion (PE). Schematics (right) indicate ECA forms retained (colored) or absent (gray) in each mutant. Scale bar, 5 µm. **c**, Mean percentage of PE-positive (PE^+^) cells exhibiting each indicated localization pattern under the four conditions. Loss of all ECA forms (Δ*wecA*) increases bipolar expansion, whereas loss of ECA_LPS_ and ECA_CYC_ (Δ*waaL* Δ*wzzE*) does not reproduce this phenotype, implicating ECA_PG_ in the regulation of polar expansion.

Deletion of *wecA*, which abolishes synthesis of all three forms of ECA^48^, dramatically altered the polarity of periplasmic expansion. Because Δ*wecA* mutants do not stain with WGA^9,48^, we could not distinguish new from old poles and therefore classified polar expansion as occurring at one or both poles. Whereas wild-type cells predominantly exhibited expansion at a single pole following sudden starvation or ciprofloxacin treatment, Δ*wecA* cells frequently exhibited bipolar expansion (**Fig. 4b,c, Supplementary Table 5**). This phenotype suggests that ECA normally contributes to restricting expansion at the old pole. Bipolar expansion was also strongly increased following mitomycin C treatment. By contrast, loss of *wecA* caused only a modest increase in bipolar expansion during globomycin treatment, consistent with aberrant Lpp crosslinking continuing to restrict membrane separation at new poles. Δ*wecA* also significantly reduced nonpolar expansion following ciprofloxacin, globomycin, and mitomycin C treatment (**Fig. S2a**), suggesting that ECA additionally influences expansion competence along the lateral envelope.

The increased frequency of bipolar expansion was not explained by differences in cell length: Δ*wecA* cells were similar in length to or longer than wild-type cells (**Fig. S2b**), arguing against more frequent division or a younger cell population. Moreover, the association between cell length and expansion localization observed in wild-type cells (**Fig. 3c**) was weakened in Δ*wecA* cells (**Fig. S2c**). Together, these observations suggest that ECA contributes to the age-dependent loss of expansion competence at cell poles.

The altered spatial pattern was attributable to loss of ECA rather than a secondary effect specific to *wecA* deletion. Plasmid-borne *wecA* restored wild-type expansion patterns following sudden starvation and globomycin or mitomycin C treatment and largely restored single-pole expansion following ciprofloxacin treatment (**Fig. S2d, Supplementary Table 6**). Deletion of other genes required for ECA precursor synthesis, *wecE*, *wecF*, and *wecG*, similarly increased bipolar expansion (**Fig. S2e, Supplementary Table 7**). These mutations perturb cell-wall synthesis through accumulation of dead-end undecaprenyl-phosphate intermediates, whereas Δ*wecA* prevents entry into the biosynthetic pathway and limits these secondary effects^49^. The shared bipolar phenotype across these mutants therefore supports a role for ECA deficiency rather than accumulation of biosynthetic intermediates. Importantly, Δ*wecE*, Δ*wecF*, and Δ*wecG* mutants retain WGA staining, allowing the identity of the expanding pole to be determined. When expansion occurred at a single pole, its localization followed the same pattern as in wild-type cells: the new pole was favored following starvation, ciprofloxacin, and mitomycin C treatment, whereas the old pole was favored following globomycin treatment. Thus, ECA deficiency primarily increases the occurrence of periplasmic expansion at both poles rather than reversing the preferred pole under each condition.

We next asked which form of ECA mediates this spatial organization. Because the biosynthetic pathway specific to ECA_PG_ remains unknown, its contribution could not be tested directly. We therefore examined Δ*waaL* mutants, which lack ECA_LPS_^50^, Δ*wzzE* mutants, which lack ECA_CYC_^51^ , and Δ*waaL* Δ*wzzE* double mutants. None reproduced the pronounced bipolar expansion phenotypes of mutants lacking all forms of ECA (**Fig. 4b,c, Fig. S2f, Supplementary Table 8**). Thus, neither ECA_LPS_ nor ECA_CYC_ appears sufficient to account for the polarity phenotype, genetically implicating ECA_PG_ as the most likely form involved in age-dependent envelope organization.

The persistence of bipolar expansion in mitomycin C-induced filaments provided further insight into the role of ECA in envelope maturation. Despite prolonged inhibition of division, 43% of mitomycin C-treated Δ*wecA* filaments exhibited bipolar expansion (**Fig. 4c**), indicating that both poles can retain expansion competence long after their formation in the absence of ECA. However, bipolar expansion was less frequent following mitomycin C treatment than following starvation (82%) or ciprofloxacin treatment (62%), suggesting that polar expansion competence can still decline with time without ECA. Together, these findings identify ECA as a molecular determinant of age-dependent envelope organization and genetically implicate ECA_PG_ as the responsible form. Rather than being solely responsible for envelope maturation, ECA contributes to the progressive loss of expansion competence as newly synthesized envelope ages.

### Polar and nonpolar periplasmic expansion are separately regulated during envelope aging

Polar and nonpolar periplasmic expansion were largely mutually exclusive under the conditions examined above (**Fig. 1**, **Fig. 3a,b**), raising the possibility that expansion shifts to the lateral envelope only because the poles lose expansion competence. However, polar and nonpolar expansion coexisted in 14% of mitomycin C-treated wild-type cells and 18% of mitomycin C-treated Δ*wecA* cells (**Fig. 4c**), suggesting that the two behaviors need not be mutually exclusive.

To test whether loss of polar competence is required for nonpolar expansion, we combined deletion of *wecA*, which allows both poles to retain expansion competence, with cephalexin treatment, which shifts competence strongly to nonpolar sites. Strikingly, polar and nonpolar expansion coexisted in 60–65% of cephalexin-pretreated Δ*wecA* cells following sudden starvation or treatment with ciprofloxacin or mitomycin C (**Fig. 5, Fig. S3a, Supplementary Table 9**). Polar expansion frequency remained similar to that in Δ*wecA* cells without cephalexin treatment (**Fig. S3b**), whereas nonpolar expansion occurred at frequencies similar to those in cephalexin-treated wild-type cells (**Fig. S3c**). Thus, the emergence of nonpolar expansion competence does not require the loss of polar competence; both can be maintained within the same cell. The Δ*waaL* Δ*wzzE* mutant did not reproduce the Δ*wecA* phenotype under these conditions (**Fig. S3d, Supplementary Table 10**), further implicating ECA_PG_ in the regulation of polar periplasmic expansion.

**Figure 5:**
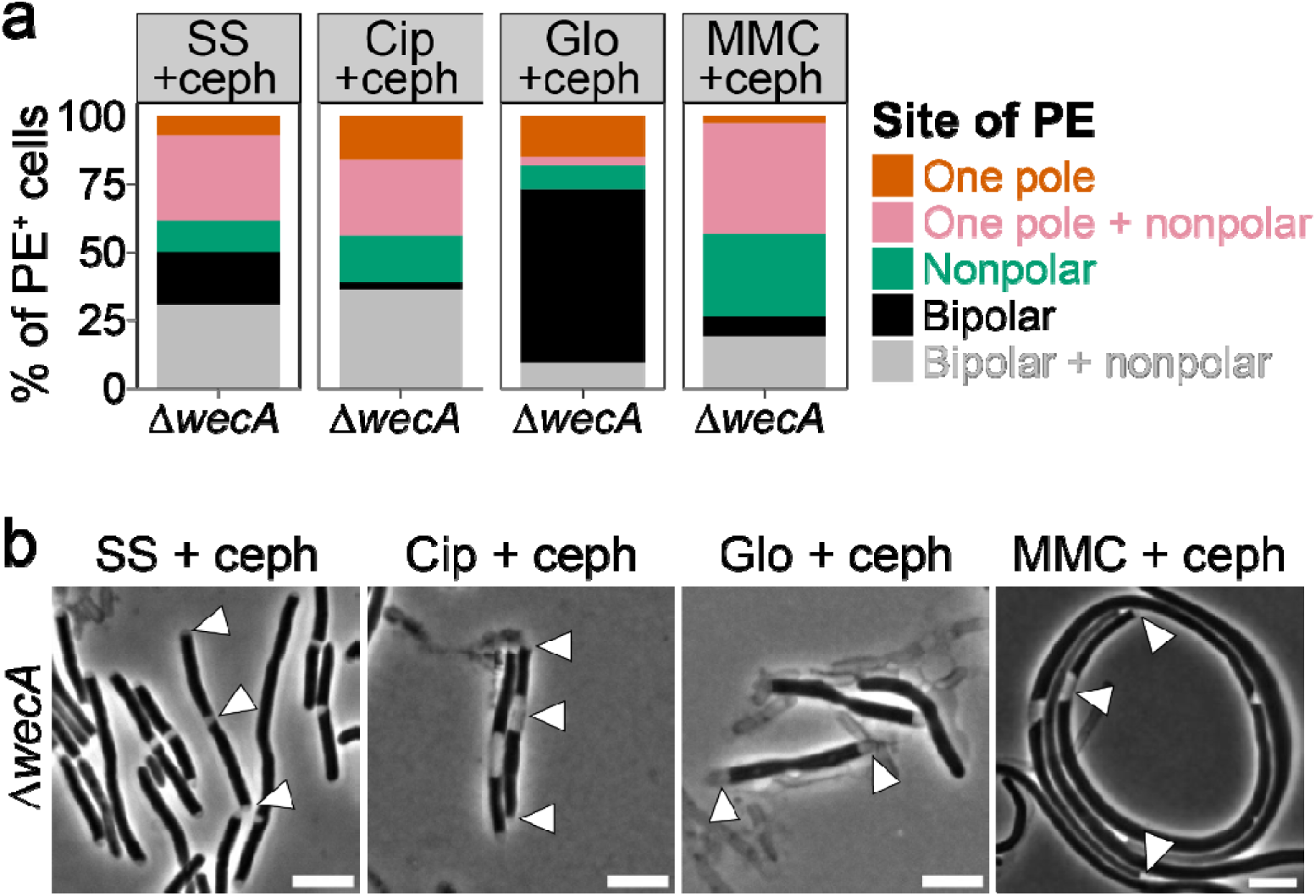
Polar and nonpolar periplasmic expansion are separately regulated during envelope aging. Δ*wecA* mutants were pretreated with cephalexin for 60 minutes before exposure to sudden starvation (SS), ciprofloxacin (Cip), globomycin (Glo), or mitomycin C (MMC), with cephalexin maintained throughout treatment. **a**, Mean percentage of cells exhibiting each indicated pattern of periplasmic expansion (PE), calculated relative to all PE-positive (PE^+^) cells. **b**, Representative phase-contrast images of Δ*wecA* cells following the indicated treatments. Polar and nonpolar expansion frequently coexist within individual cells, demonstrating that acquisition of nonpolar expansion competence does not require loss of polar competence. White arrowheads indicate sites of periplasmic expansion. Scale bars, 5 µm.

Loss of Δ*wecA* substantially reduced the frequency of nonpolar periplasmic expansion in globomycin treated filaments, resulting in only 15% of cells exhibiting both polar and nonpolar expansion. These data further support a role for ECA not only in polar expansion, but also nonpolar expansion (**Fig. S2a**). Nevertheless, cephalexin pretreatment restored bipolar expansion in globomycin-treated Δ*wecA* cells (**Fig. 5**), consistent with the model that aberrant Lpp crosslinking preferentially restricts membrane separation in recently synthesized septal envelope.

Together, these findings indicate that envelope maturation regulates polar and nonpolar periplasmic expansion through separable, but not necessarily independent, processes. ECA contributes to the progressive loss of expansion competence at aging poles, whereas nonpolar expansion can emerge without a corresponding loss of polar competence. These results support a model in which developmental history establishes spatially distinct states across the cell envelope rather than simply transferring periplasmic expansion competence from one cellular region to another.

## Discussion

Symmetric division is generally assumed to produce daughter cells with uniform cellular organization, despite the different developmental histories of the poles they inherit (**Fig. 6a**). Here, we show that pole age corresponds to a transient difference in the physical behavior of the *E. coli* cell envelope. Using periplasmic expansion as a spatial readout, we find that newly formed poles are preferentially competent for membrane separation, whereas this competence declines as the envelope matures (**Fig. 6b**). Preventing division shifts expansion away from aging poles and toward the lateral envelope, demonstrating that expansion localization reflects local envelope history rather than polar identity alone. Thus, morphologically symmetric division generates daughter cells containing envelope regions that are transiently physically distinct.

**Figure 6:**
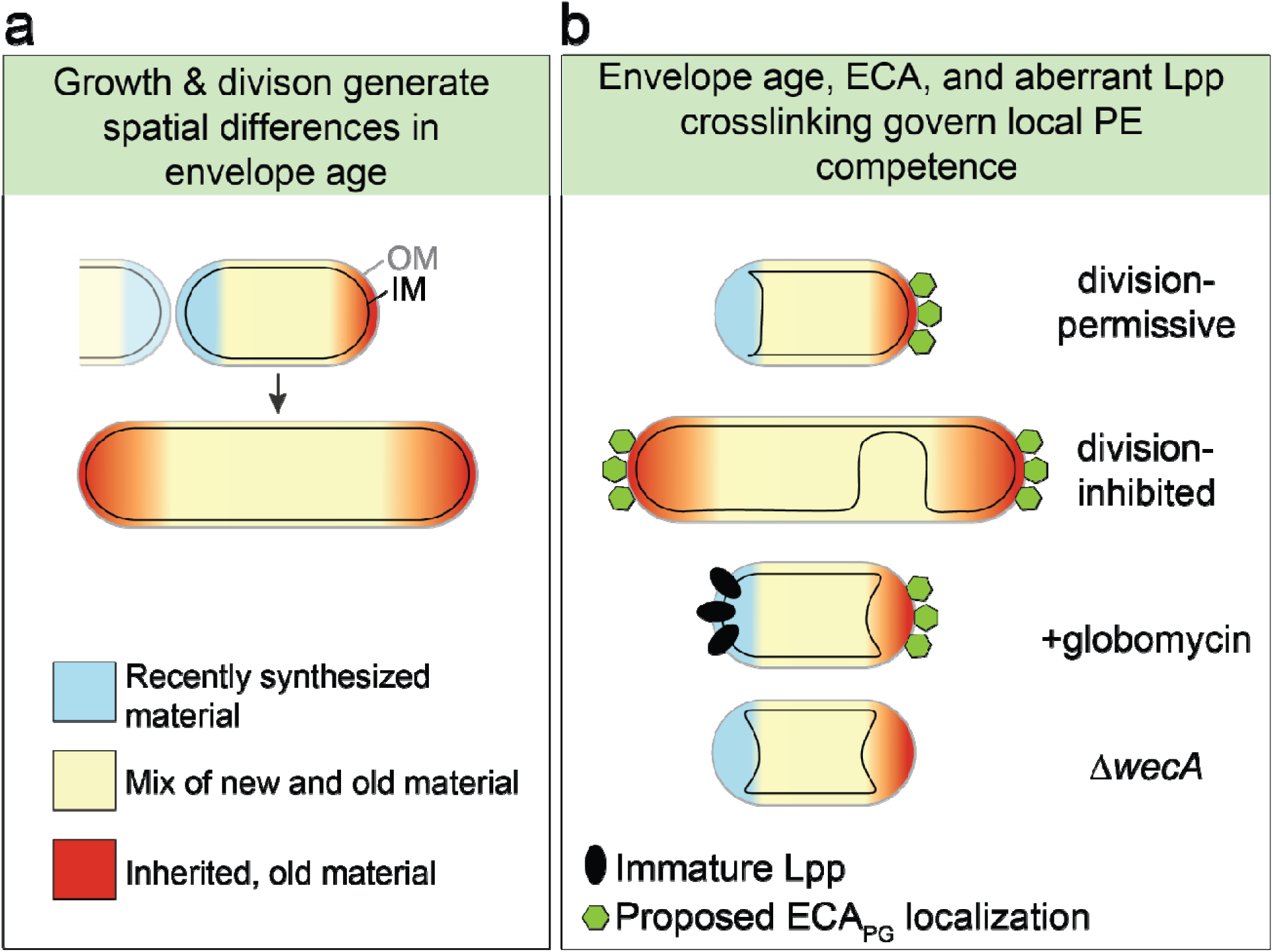
Developmental history establishes spatial differences in periplasmic expansion competence. **a**, Schematic illustrating the spatial distribution of envelope age in a recently divided cell (top) and a division-inhibited, elongated cell (bottom). **b,** Schematic illustrating the spatial distribution of periplasmic expansion (PE) competence in several conditions. In a division-permissive wild-type cell, older poles become less competent for expansion and lateral envelope becomes more competent for expansion. This standard developmental programming of PE competence is subverted by perturbations to the envelope. Aberrant Lpp crosslinking during globomycin treatment inverts PE polarity by rendering the new pole incompetent, while cells lacking ECA contain two functionally new poles that are competent for expansion. These data suggest the possibility that ECA_PG_, the genetically implicated form of ECA responsible for polar PE preference, couples envelope aging to PE competence by demarcating regions of aged envelope.

ECA contributes to this developmental transition. Loss of ECA allows both poles to retain periplasmic expansion competence across multiple perturbations (**Fig. 6b**), whereas eliminating ECA_LPS_ and ECA_CYC_ does not reproduce this phenotype, genetically implicating ECA_PG_ as the most likely mediator. Importantly, ECA does not simply permit or inhibit expansion globally. In Δ*wecA* cells, polar expansion can persist even as division inhibition promotes nonpolar expansion, allowing both behaviors to coexist within individual cells and arguing against a model in which a global physiological response selects a single permissive state. Instead, different regions of the same envelope can simultaneously exhibit distinct responses to the same perturbation. The loss of polar competence and emergence of lateral competence are therefore separable processes, with ECA contributing particularly to the former. The persistence of some age-dependent restriction of polar expansion in ECA-deficient cells further suggests that ECA is not the sole determinant of envelope maturation.

How ECA contributes to this spatial organization remains unclear. ECA_PG_ is a major ECA form associated with the outer membrane^47^, although its precise distribution between membrane leaflets remains uncertain^52^. Its location in the outer membrane raises the question of how it influences a process involving separation of the inner membrane from the cell wall and outer membrane. One possibility is that ECA_PG_ directly modifies the physical properties of the outer membrane, whose unusual lipid and protein composition contributes substantially to envelope rigidity and restricted lateral mobility^23^. Molecular dynamics simulations suggest that ECA_PG_ can alter membrane packing and hydrophobic thickness^53^, raising the possibility that its abundance or organization influences local membrane properties. Alternatively, ECA_PG_ could act indirectly by altering the localization, assembly, or activity of other envelope components, as observed for other bacterial membrane lipids, including cardiolipin^14^ and membrane protein integrase (MPIase)^54,55^. In either case, our results suggest that envelope age is not simply a chronological property but reflects progressive molecular remodeling after synthesis. The restricted lateral mobility characteristic of the outer membrane could help preserve such differences as the cell grows. Although we have not established that ECA_PG_ is differentially distributed between new and old poles, the persistence of bipolar expansion in ECA-deficient cells suggests that ECA contributes to the maturation of newly formed poles. One attractive model is that newly synthesized septal envelope initially differs in ECA_PG_ abundance or organization and progressively acquires a mature state after division (**Fig. 6b**).

The behavior of Lpp provides an additional example of how local envelope architecture can override age-dependent preferences for periplasmic expansion. Globomycin-induced aberrant crosslinking of Lpp appears to restrict membrane separation in newly synthesized envelope, reversing the usual new-pole bias and favoring expansion at the old pole (**Fig. 6b**). Preventing septation removes this strong preference for the old pole and permits expansion at either pre-existing pole and lateral sites. Thus, the spatial pattern of periplasmic expansion is not dictated by a dedicated polar landmark alone but emerges from the molecular architecture and developmental state of the envelope at each location.

These transient differences generated by division provide a potential mechanism for establishing bacterial polarity. Septal synthesis occurs rapidly relative to elongation^6,7^, generating a newly formed pole whose molecular composition has had less time to mature than either the lateral envelope—which contains a mixture of old and new material––or the inherited old pole. Division therefore creates a temporal window during which the two poles are physically nonequivalent even though the daughter cells are morphologically symmetric. Proteins or complexes that recognize, are excluded from, or become trapped within this transient state could convert short-lived differences in envelope age into persistent molecular asymmetry. In this model, polar identity need not originate from a pre-existing landmark that distinguishes one pole from the other; instead, a molecular landmark could emerge from the distinct material state generated during septal synthesis itself. Such a mechanism could help explain how new- and old-pole-specific localization arises in *E. coli* and other bacteria that grow by dispersed envelope synthesis without requiring an overtly asymmetric developmental program.

Overall, our findings argue that the Gram-negative cell envelope is not a physically uniform shell but a spatially and developmentally patterned material. Its local properties retain information about when and where envelope was synthesized, providing a potential physical record of cellular history. By revealing these otherwise hidden states, periplasmic expansion exposes a route by which symmetric growth and division can generate the asymmetry required for bacterial organization and polarity.

## Methods

### Bacterial strains, plasmids, and growth conditions

Strains and plasmids used in this study are listed in **Supplementary Table 11**. Deletion strains were generated by P1 transduction from the Keio collection into the MG1655 background. Kanamycin resistance cassettes were removed via FLP-mediated recombination to generate markerless alleles. Unless otherwise noted, strains were cultured in lysogeny broth (LB; 1% (w/v) tryptone, 1% (w/v) NaCl, 0.5% (w/v) yeast extract) at 37 °C with shaking at 200 rpm. Ampicillin (100 µg/mL) was added for plasmid maintenance. M9 salts solution was prepared by diluting a 5X M9 salts stock (64 g/L Na_2_HPO_4_•7H_2_O, 15 g/L KH_2_PO_4_, 2.5 g/L NaCl, 5.0 g/L NH_4_Cl) to 1X with the addition of 1 mM MgSO_4_ and 0.1 mM CaCl_2_ prior to inoculation.

### Periplasmic expansion assay

As described previously^43^, cells were grown to mid-exponential phase, diluted to an OD_600_ of 0.005, and harvested upon reaching early exponential phase (OD_600_ = 0.1–0.2). For antibiotic-induced periplasmic expansion, cells were spotted onto LB pads solidified with 1% agarose containing either 10 µg/mL ciprofloxacin, 20 µg/mL globomycin, or 18 µg/mL mitomycin C. Starvation-mediated periplasmic expansion was performed as described previously^42^ by pelleting cells at 6,010 × *g* for 1 min and washing three times with 1X M9 salts. Cells were then spotted onto pads of 1X M9 medium solidified with 1% agarose. In globomycin pretreatment experiments, the drug was added to log-phase cultures 5 min before harvesting, followed by the same washing procedure.

Periplasmic expansion phenotypes were assessed by phase-contrast microscopy and manually classified based on the spatial distribution of phase-bright regions indicative of periplasmic expansion. To distinguish new from old poles, cells were subjected to a fluorescent pulse-chase with tetramethylrhodamine-conjugated wheat germ agglutinin (WGA-TMR; Thermo Fisher Scientific). Cells were incubated with WGA-TMR for 40 min, washed three times in fresh LB, and then allowed to grow for an additional 40 min to permit the synthesis of unlabeled new poles before stress induction^42^.

All imaging was performed on a Nikon Ti2 or Ti-E inverted microscope equipped with a temperature-controlled stage (OKO labs) and a 100× Plan Apo oil objective (NA = 1.45, Ph3) using Nikon NIS-Elements software. The Ti2-E was equipped with a Lumencor SOLA LED light engine (Lumencore), and an ORCA-Fusion sCMOS camera (Hamamatsu Photonics). The Ti-E was equipped with an X-Cite 120 LED light source (Lumen Dynamics), and an ORCA-ERG CCD camera (Hamamatsu Photonics, Bridgewater, NJ). Filter cubes were purchased from Chroma Technology Corporation.

### Cell length quantification

Cell lengths were measured using the MicrobeJ plugin in FIJI. For analyses of filamentous cells, log-phase cultures were pretreated with 6.95 µg/mL cephalexin for 1 h before stress induction; cephalexin was maintained in the imaging medium throughout the periplasmic expansion assay.

## Acknowledgements

We thank Angela Mitchell for providing strains; Angela Mitchell and Kumaran Ramamurthi for comments on the manuscript; and Ryan Valdez and Nina Zheng for plasmid construction. This work was supported by NIH grants R35 GM127331 (to P.A.L.) and DP1 DK147449 (to K.C.H.), NSF grant EF-2125383 (to K.C.H.), a James S. McDonnell Postdoctoral Fellowship (to H.S.), an Ignite Interdisciplinary Grant (to A.M.B. and P.A.L.), and a Howard Schneiderman Fellowship (to A.M.B.).

## Contributions

A.M.B, K.C.H., and P.A.L. conceived the project, designed the study, and wrote the paper. A.M.B. and H.S. performed the experiments and analyzed the data.

## Supplementary Tables

**Supplementary Table 1:** Localization of periplasmic expansion under different stress conditions. Mean percentage of cells exhibiting each indicated pattern of periplasmic expansion following sudden starvation, ciprofloxacin, globomycin, or mitomycin C treatment. Percentages were calculated relative to all cells exhibiting periplasmic expansion. Localization categories are mutually exclusive, and cells exhibiting expansion at multiple sites were assigned to the corresponding combined category. Values represent mean ± standard deviation (SD) across *n* independent experiments.

| **Condition** | **Site of PE** | **Mean %** | **SD** | ***n*** |
|---|---|---|---|---|
| Sudden starvation | Bipolar + nonpolar | 0 | 0 | 3 |
| Sudden starvation | Bipolar | 0 | 0 | 3 |
| Sudden starvation | Old pole + nonpolar | 0 | 0 | 3 |
| Sudden starvation | Old pole | 10.3 | 1.5 | 3 |
| Sudden starvation | Nonpolar | 0 | 0 | 3 |
| Sudden starvation | New pole + nonpolar | 0 | 0 | 3 |
| Sudden starvation | New pole | 89.7 | 1.5 | 3 |
| Ciprofloxacin | Bipolar + nonpolar | 0 | 0 | 3 |
| Ciprofloxacin | Bipolar | 1.8 | 3.1 | 3 |
| Ciprofloxacin | Old pole + nonpolar | 0 | 0 | 3 |
| Ciprofloxacin | Old pole | 7.6 | 6.8 | 3 |
| Ciprofloxacin | Nonpolar | 13.4 | 5.7 | 3 |
| Ciprofloxacin | New pole + nonpolar | 0 | 0 | 3 |
| Ciprofloxacin | New pole | 77.2 | 1.1 | 3 |
| Globomycin | Bipolar+ nonpolar | 0 | 0 | 4 |
| Globomycin | Bipolar | 0.9 | 1.1 | 4 |
| Globomycin | Old pole + nonpolar | 0 | 0 | 4 |
| Globomycin | Old pole | 89.9 | 7.2 | 4 |
| Globomycin | Nonpolar | 3.8 | 4.4 | 4 |
| Globomycin | New pole + nonpolar | 0 | 0 | 4 |
| Globomycin | New pole | 5.5 | 4.6 | 4 |
| Mitomycin C | Bipolar+ nonpolar | 8.3 | 5.1 | 3 |
| Mitomycin C | Bipolar | 1.1 | 2 | 3 |
| Mitomycin C | Old pole + nonpolar | 1.1 | 2 | 3 |
| Mitomycin C | Old pole | 1.1 | 2 | 3 |
| Mitomycin C | Nonpolar | 78.9 | 6 | 3 |
| Mitomycin C | New pole + nonpolar | 4.5 | 7.9 | 3 |
| Mitomycin C | New pole | 4.9 | 4.2 | 3 |

**Supplementary Table 2:**
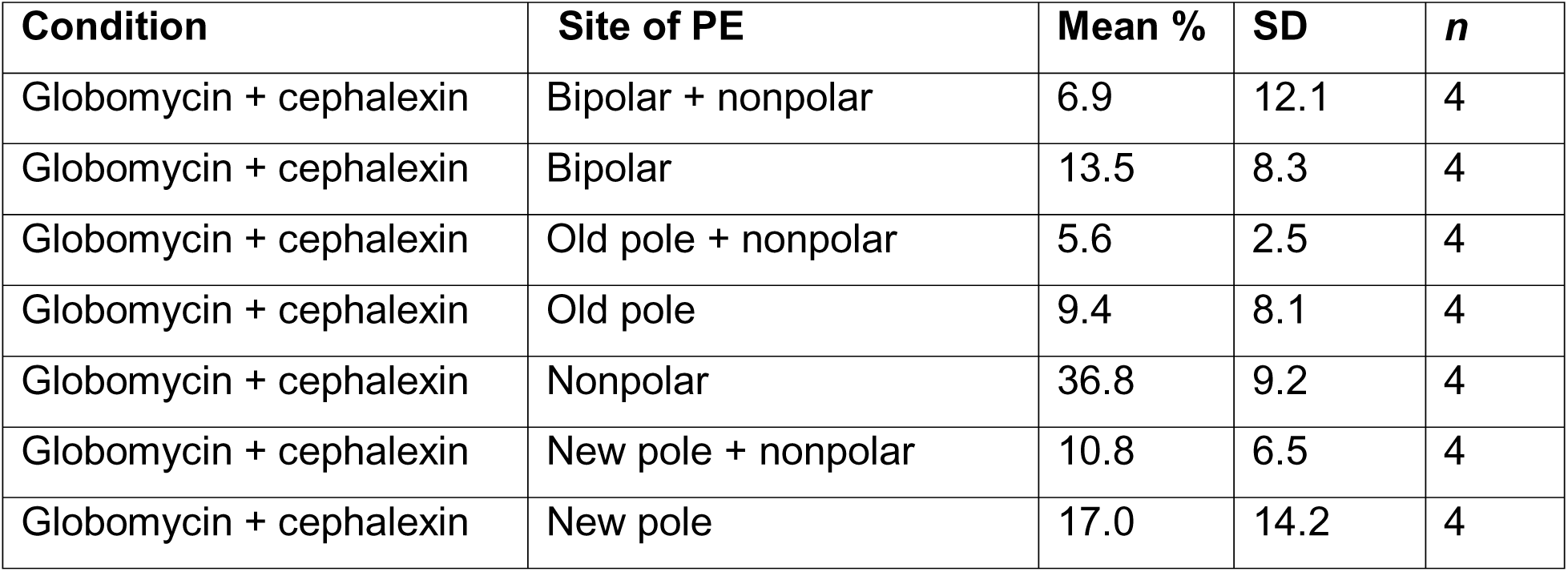
Localization of globomycin-induced periplasmic expansion following division inhibition. Mean percentage of cells exhibiting periplasmic expansion at the indicated sites following globomycin treatment with or without cephalexin pretreatment. Inclusive localization frequencies count cells exhibiting expansion at a given site regardless of whether expansion also occurs elsewhere; thus, cells may contribute to multiple categories. Exclusive localization categories describe mutually exclusive combinations of expansion sites, with each cell counted once. Percentages were calculated relative to all cells exhibiting periplasmic expansion. Values are reported as mean ± SD across *n* independent experiments.

| **Condition** | **Site of PE** | **Mean %** | **SD** | ***n*** |
|---|---|---|---|---|
| Globomycin + cephalexin | Bipolar + nonpolar | 6.9 | 12.1 | 4 |
| Globomycin + cephalexin | Bipolar | 13.5 | 8.3 | 4 |
| Globomycin + cephalexin | Old pole + nonpolar | 5.6 | 2.5 | 4 |
| Globomycin + cephalexin | Old pole | 9.4 | 8.1 | 4 |
| Globomycin + cephalexin | Nonpolar | 36.8 | 9.2 | 4 |
| Globomycin + cephalexin | New pole + nonpolar | 10.8 | 6.5 | 4 |
| Globomycin + cephalexin | New pole | 17.0 | 14.2 | 4 |

**Supplementary Table 3:** Localization of starvation-induced periplasmic expansion following globomycin pretreatment. Mean percentage of cells exhibiting each indicated pattern of periplasmic expansion following sudden starvation after a 5-minute globomycin pretreatment. Localization categories are mutually exclusive, with cells exhibiting expansion at multiple sites assigned to the corresponding combined category. Percentages were calculated relative to all cells exhibiting periplasmic expansion. Values are reported as mean ± SD across *n* independent experiments.

| **Condition** | **Site of PE** | **Mean %** | **SD** | ***n*** |
|---|---|---|---|---|
| Sudden starvation + globomycin | Bipolar + nonpolar | 0.0 | 0.0 | 3 |
| Sudden starvation + globomycin | Bipolar | 13.8 | 10.0 | 3 |
| Sudden starvation + globomycin | Old pole + nonpolar | 0.0 | 0.0 | 3 |
| Sudden starvation + globomycin | Old pole | 71.2 | 8.4 | 3 |
| Sudden starvation + globomycin | Nonpolar | 1.7 | 2.0 | 3 |
| Sudden starvation + globomycin | New pole + nonpolar | 0.0 | 0.0 | 3 |
| Sudden starvation + globomycin | New pole | 13.3 | 6.6 | 3 |

**Supplementary Table 4:**
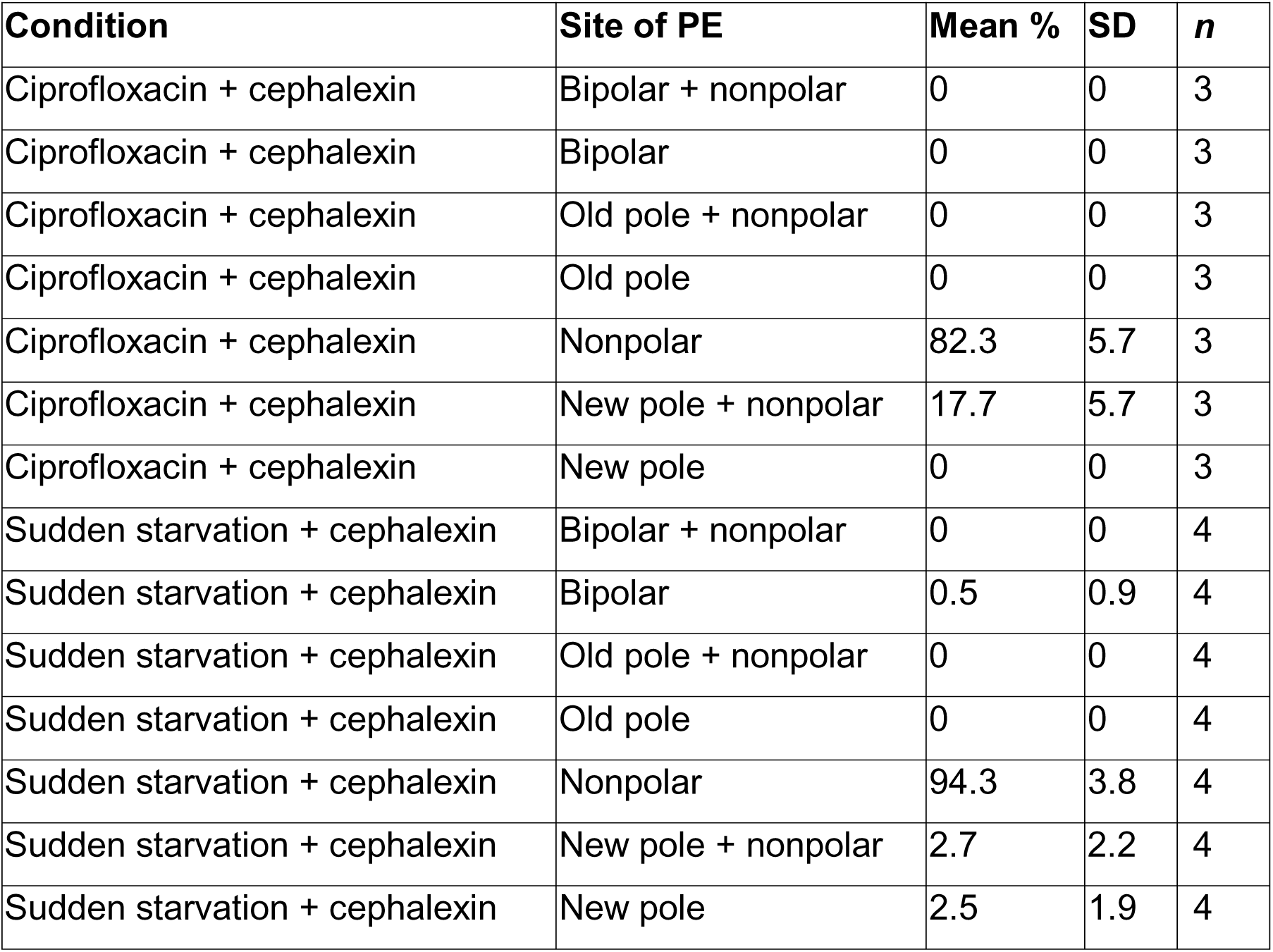
Localization of periplasmic expansion following division inhibition and subsequent starvation or ciprofloxacin treatment. Mean percentage of cells exhibiting each indicated pattern of periplasmic expansion following cephalexin pretreatment and subsequent sudden starvation or ciprofloxacin treatment. Localization categories are mutually exclusive, with cells exhibiting expansion at multiple sites assigned to the corresponding combined category. Percentages were calculated relative to all cells exhibiting periplasmic expansion. Values are reported as mean ± SD across *n* independent experiments.

| **Condition** | **Site of PE** | **Mean %** | **SD** | ***n*** |
|---|---|---|---|---|
| Ciprofloxacin + cephalexin | Bipolar + nonpolar | 0 | 0 | 3 |
| Ciprofloxacin + cephalexin | Bipolar | 0 | 0 | 3 |
| Ciprofloxacin + cephalexin | Old pole + nonpolar | 0 | 0 | 3 |
| Ciprofloxacin + cephalexin | Old pole | 0 | 0 | 3 |
| Ciprofloxacin + cephalexin | Nonpolar | 82.3 | 5.7 | 3 |
| Ciprofloxacin + cephalexin | New pole + nonpolar | 17.7 | 5.7 | 3 |
| Ciprofloxacin + cephalexin | New pole | 0 | 0 | 3 |
| Sudden starvation + cephalexin | Bipolar + nonpolar | 0 | 0 | 4 |
| Sudden starvation + cephalexin | Bipolar | 0.5 | 0.9 | 4 |
| Sudden starvation + cephalexin | Old pole + nonpolar | 0 | 0 | 4 |
| Sudden starvation + cephalexin | Old pole | 0 | 0 | 4 |
| Sudden starvation + cephalexin | Nonpolar | 94.3 | 3.8 | 4 |
| Sudden starvation + cephalexin | New pole + nonpolar | 2.7 | 2.2 | 4 |
| Sudden starvation + cephalexin | New pole | 2.5 | 1.9 | 4 |

**Supplementary Table 5:** Effects of ECA deficiency on the spatial localization of periplasmic expansion. Mean percentage of wild-type (WT), Δ*wecA*, and Δ*waaL* Δ*wzzE* cells exhibiting each indicated pattern of periplasmic expansion following sudden starvation, ciprofloxacin, globomycin, or mitomycin C treatment. Because Δ*wecA* cells cannot be reliably labeled with wheat germ agglutinin (WGA), polar expansion was classified as occurring at one pole or both poles without distinguishing new and old poles. Localization categories are mutually exclusive, with cells exhibiting expansion at multiple sites assigned to the corresponding combined category. Percentages were calculated relative to all cells exhibiting periplasmic expansion. Values represent mean ± SD across *n* independent experiments.

| **Condition** | **Genotype** | **Site of PE** | **Mean %** | **SD** | ***n*** |
|---|---|---|---|---|---|
| Sudden starvation | WT | Bipolar + nonpolar | 0.0 | 0.0 | 6 |
| Sudden starvation | WT | Bipolar | 1.8 | 2.5 | 6 |
| Sudden starvation | WT | One pole + nonpolar | 0.3 | 0.6 | 6 |
| Sudden starvation | WT | One pole | 95.9 | 5.0 | 6 |
| Sudden starvation | WT | Nonpolar | 2.0 | 2.6 | 6 |
| Sudden starvation | Δ*wecA* | Bipolar + nonpolar | 0.0 | 0.0 | 3 |
| Sudden starvation | Δ*wecA* | Bipolar | 82.4 | 5.5 | 3 |
| Sudden starvation | Δ*wecA* | One pole + nonpolar | 0.0 | 0.0 | 3 |
| Sudden starvation | Δ*wecA* | One pole | 17.6 | 5.5 | 3 |
| Sudden starvation | Δ*wecA* | Nonpolar | 0.0 | 0.0 | 3 |
| Sudden starvation | Δ*waaL* Δ*wzzE* | Bipolar + nonpolar | 0.0 | 0.0 | 3 |
| Sudden starvation | Δ*waaL* Δ*wzzE* | Bipolar | 0.0 | 0.0 | 3 |
| Sudden starvation | Δ*waaL* Δ*wzzE* | One pole + nonpolar | 0.0 | 0.0 | 3 |
| Sudden starvation | Δ*waaL* Δ*wzzE* | One pole | 97.8 | 1.2 | 3 |
| Sudden starvation | Δ*waaL* Δ*wzzE* | Nonpolar | 2.2 | 1.2 | 3 |
| Ciprofloxacin | WT | Bipolar + nonpolar | 0.5 | 0.9 | 3 |
| Ciprofloxacin | WT | Bipolar | 2.8 | 1.1 | 3 |
| Ciprofloxacin | WT | One pole + nonpolar | 3.6 | 2.7 | 3 |
| Ciprofloxacin | WT | One pole | 76.4 | 8.7 | 3 |
| Ciprofloxacin | WT | Nonpolar | 16.8 | 5.5 | 3 |
| Ciprofloxacin | Δ*wecA* | Bipolar + nonpolar | 0.0 | 0.0 | 3 |
| Ciprofloxacin | Δ*wecA* | Bipolar | 62.3 | 9.9 | 3 |
| Ciprofloxacin | Δ*wecA* | One pole + nonpolar | 0.0 | 0.0 | 3 |
| Ciprofloxacin | Δ*wecA* | One pole | 37.3 | 9.4 | 3 |
| Ciprofloxacin | Δ*wecA* | Nonpolar | 0.5 | 0.8 | 3 |
| Ciprofloxacin | Δ*waaL* Δ*wzzE* | Bipolar + nonpolar | 0.0 | 0.0 | 3 |
| Ciprofloxacin | Δ*waaL* Δ*wzzE* | Bipolar | 9.1 | 2.7 | 3 |
| Ciprofloxacin | Δ*waaL* Δ*wzzE* | One pole + nonpolar | 3.9 | 1.2 | 3 |
| Ciprofloxacin | Δ*waaL* Δ*wzzE* | One pole | 83.2 | 2.8 | 3 |
| Ciprofloxacin | Δ*waaL* Δ*wzzE* | Nonpolar | 3.8 | 1.9 | 3 |
| Globomycin | WT | Bipolar + nonpolar | 0.0 | 0.0 | 5 |
| Globomycin | WT | Bipolar | 1.5 | 1.5 | 5 |
| Globomycin | WT | One pole + nonpolar | 1.1 | 1.5 | 5 |
| Globomycin | WT | One pole | 90.5 | 3.5 | 5 |
| Globomycin | WT | Nonpolar | 6.9 | 1.9 | 5 |
| Globomycin | Δ*wecA* | Bipolar + nonpolar | 0.0 | 0.0 | 3 |
| Globomycin | Δ*wecA* | Bipolar | 11.4 | 6.0 | 3 |
| Globomycin | Δ*wecA* | One pole + nonpolar | 0.6 | 1.1 | 3 |
| Globomycin | Δ*wecA* | One pole | 86.9 | 7.0 | 3 |
| Globomycin | Δ*wecA* | Nonpolar | 1.1 | 0.5 | 3 |
| Globomycin | Δ*waaL* Δ*wzzE* | Bipolar + nonpolar | 0.0 | 0.0 | 3 |
| Globomycin | Δ*waaL* Δ*wzzE* | Bipolar | 1.3 | 1.2 | 3 |
| Globomycin | Δ*waaL* Δ*wzzE* | One pole + nonpolar | 1.9 | 1.7 | 3 |
| Globomycin | Δ*waaL* Δ*wzzE* | One pole | 77.3 | 3.9 | 3 |
| Globomycin | Δ*waaL* Δ*wzzE* | Nonpolar | 19.4 | 2.9 | 3 |
| Mitomycin C | WT | Bipolar + nonpolar | 3.5 | 6.1 | 3 |
| Mitomycin C | WT | Bipolar | 0.0 | 0.0 | 3 |
| Mitomycin C | WT | One pole + nonpolar | 21.8 | 15.3 | 3 |
| Mitomycin C | WT | One pole | 3.8 | 3.4 | 3 |
| Mitomycin C | WT | Nonpolar | 70.9 | 20.9 | 3 |
| Mitomycin C | Δ*wecA* | Bipolar + nonpolar | 13.1 | 8.2 | 3 |
| Mitomycin C | Δ*wecA* | Bipolar | 29.5 | 5.0 | 3 |
| Mitomycin C | Δ*wecA* | One pole + nonpolar | 5.3 | 2.0 | 3 |
| Mitomycin C | Δ*wecA* | One pole | 18.7 | 9.1 | 3 |
| Mitomycin C | Δ*wecA* | Nonpolar | 33.5 | 12.3 | 3 |
| Mitomycin C | Δ*waaL* Δ*wzzE* | Bipolar + nonpolar | 1.1 | 1.9 | 3 |
| Mitomycin C | Δ*waaL* Δ*wzzE* | Bipolar | 0.0 | 0.0 | 3 |
| Mitomycin C | Δ*waaL* Δ*wzzE* | One pole + nonpolar | 10.5 | 8.2 | 3 |
| Mitomycin C | Δ*waaL* Δ*wzzE* | One pole | 2.9 | 5.0 | 3 |
| Mitomycin C | Δ*waaL* Δ*wzzE* | Nonpolar | 85.5 | 6.8 | 3 |

**Supplementary Table 6:** Complementation of the bipolar periplasmic expansion phenotype in Δ***wecA* cells.** Mean percentage of wild-type (WT), Δ*wecA* cells carrying an empty vector (EV), and Δ*wecA* cells complemented with plasmid-borne *wecA* (pTrc-*wecA*) exhibiting bipolar periplasmic expansion following sudden starvation, ciprofloxacin, globomycin, or mitomycin C treatment. Bipolar localization includes cells exhibiting expansion at both poles, with or without additional nonpolar expansion. Percentages were calculated relative to all cells exhibiting periplasmic expansion. Values represent mean ± SD across *n* independent experiments.

| **Condition** | **Genotype** | **Site of PE (inclusive)** | **Mean %** | **SD** | ***n*** |
|---|---|---|---|---|---|
| Sudden starvation | WT | Bipolar | 2.3 | 2.4 | 4 |
| Sudden starvation | Δ*wecA*, EV | Bipolar | 79.9 | 3.1 | 3 |
| Sudden starvation | Δ*wecA,* p<sub>Trc</sub>*wecA* | Bipolar | 7.0 | 4.2 | 3 |
| Ciprofloxacin | WT | Bipolar | 3.3 | 1.5 | 3 |
| Ciprofloxacin | Δ*wecA*, EV | Bipolar | 45.3 | 4.1 | 3 |
| Ciprofloxacin | Δ*wecA,* p<sub>Trc</sub>*wecA* | Bipolar | 10.2 | 3.4 | 3 |
| Globomycin | WT | Bipolar | 1.5 | 1.5 | 5 |
| Globomycin | Δ*wecA*, EV | Bipolar | 16.8 | 15.5 | 3 |
| Globomycin | Δ*wecA,* p<sub>Trc</sub>*wecA* | Bipolar | 0.0 | 0.0 | 3 |
| Mitomycin C | WT | Bipolar | 3.5 | 6.1 | 3 |
| Mitomycin C | Δ*wecA*, EV | Bipolar | 60.6 | 23.6 | 3 |
| Mitomycin C | Δ*wecA,* p<sub>Trc</sub>*wecA* | Bipolar | 7.4 | 1.2 | 3 |

**Supplementary Table 7:**
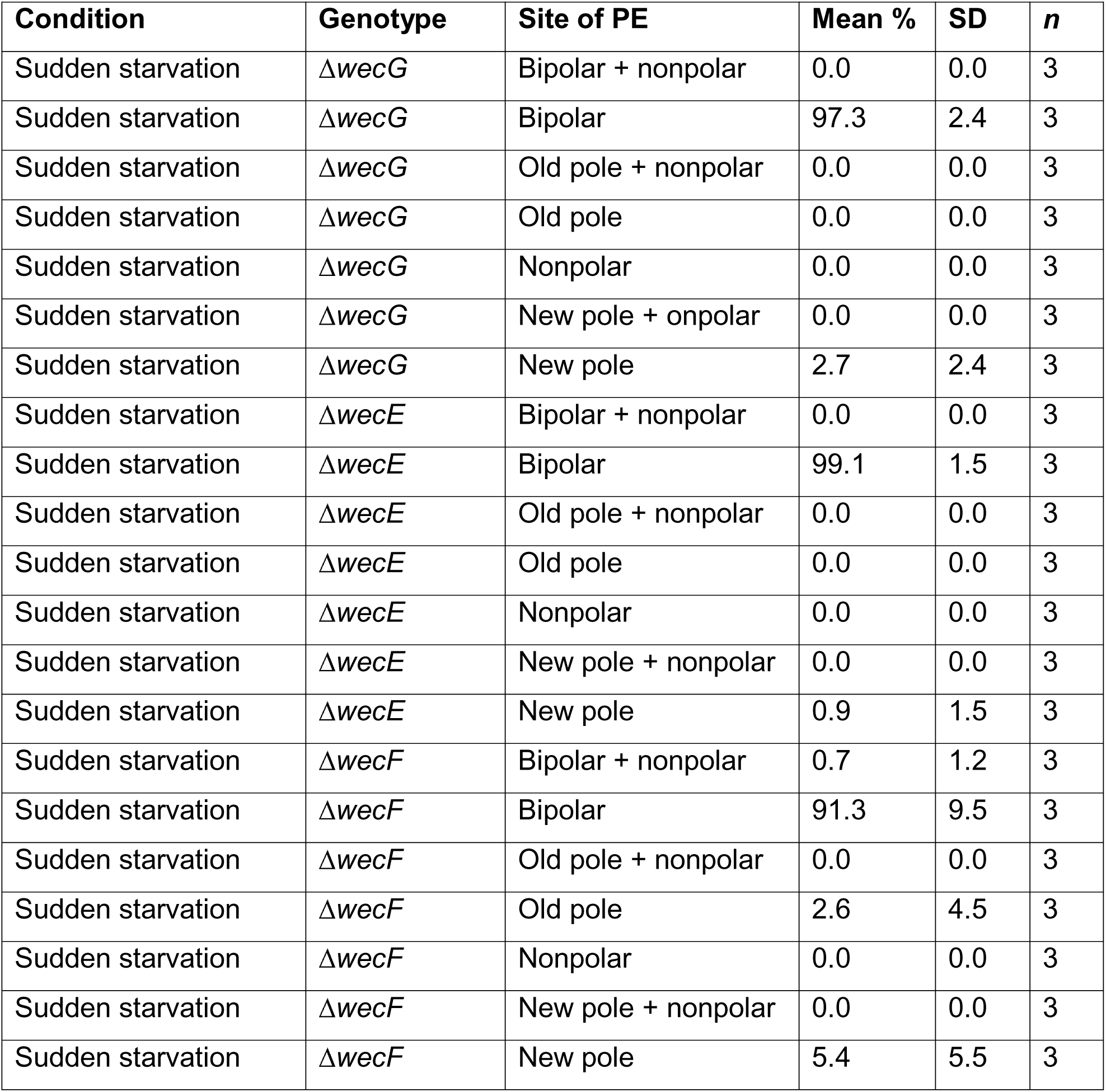
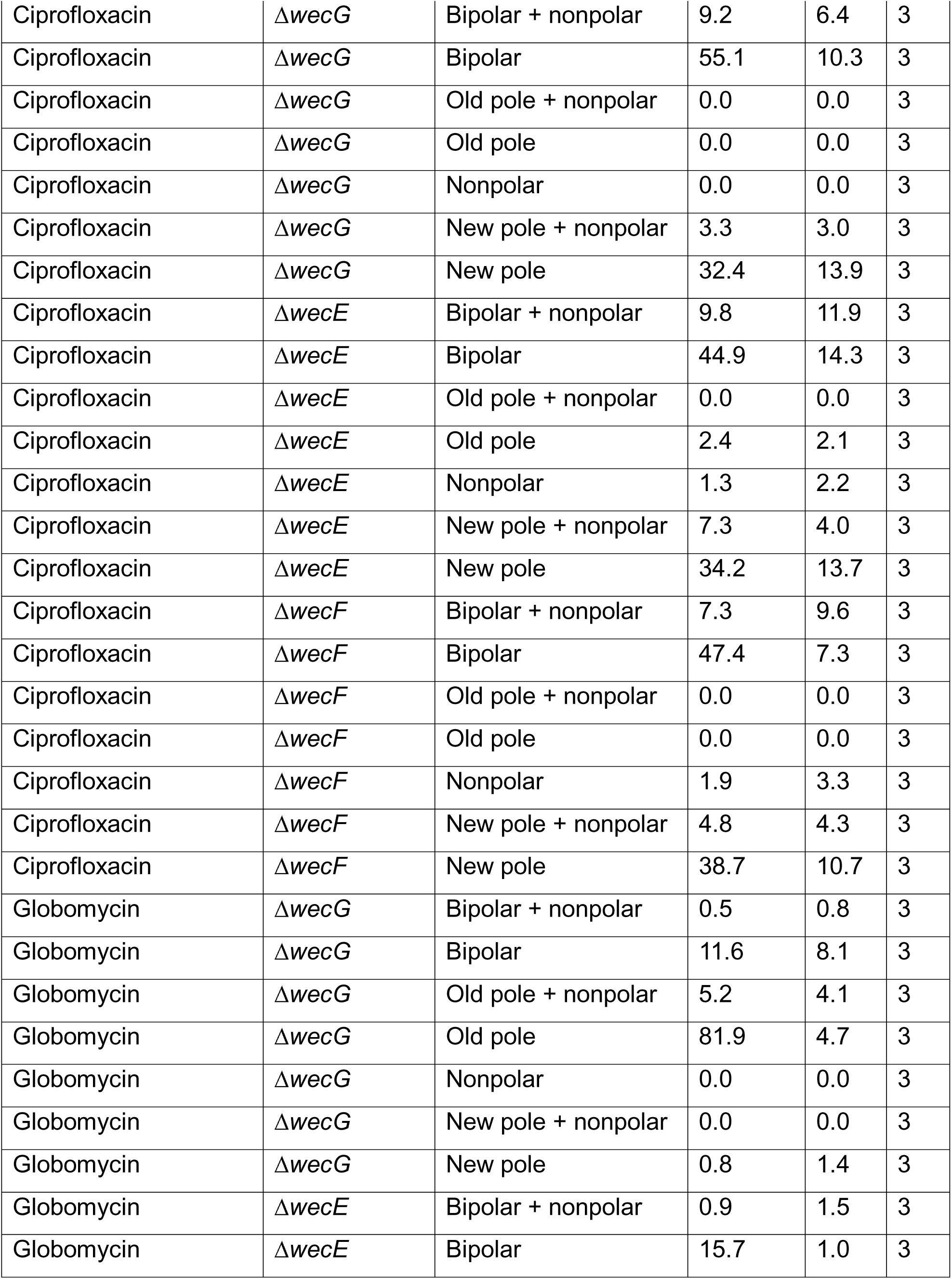
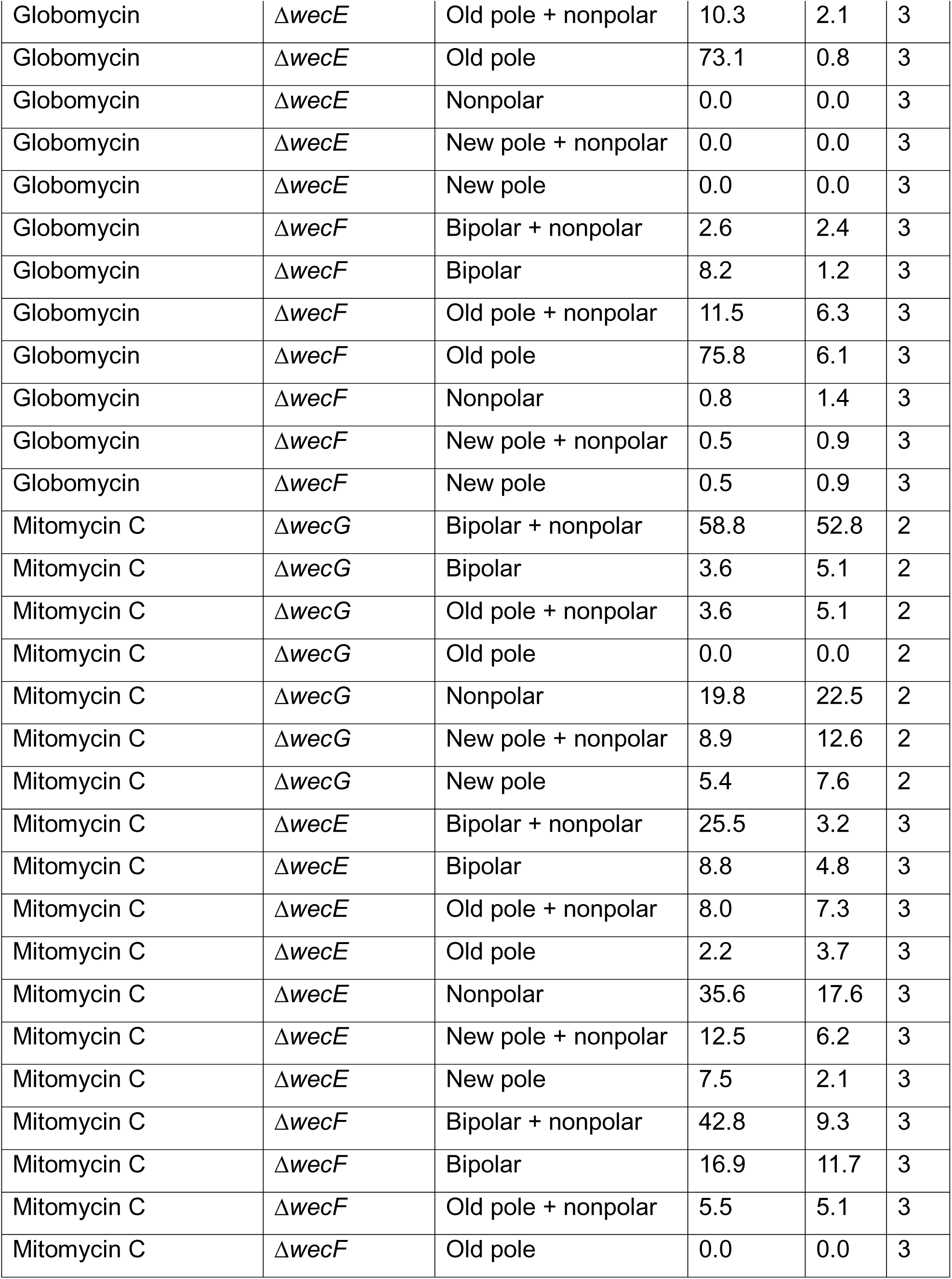
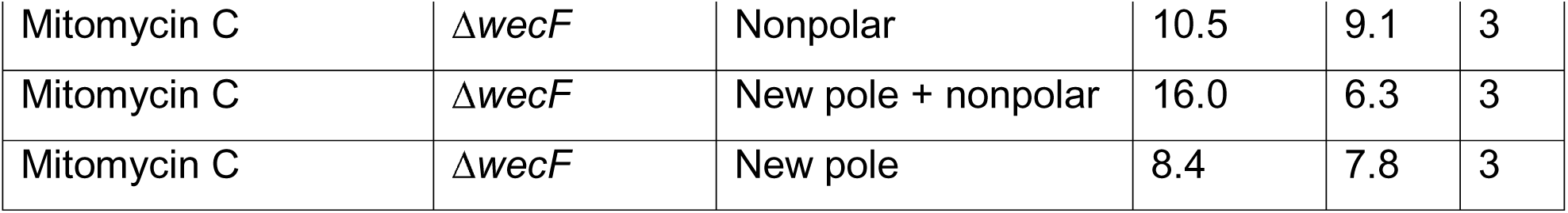
Effects of ECA biosynthesis mutants on the spatial localization of periplasmic expansion. Mean percentage of Δ*wecG*, Δ*wecE*, and Δ*wecF* cells exhibiting each indicated pattern of periplasmic expansion following sudden starvation, ciprofloxacin, globomycin, or mitomycin C treatment. Localization categories are mutually exclusive, with cells exhibiting expansion at multiple sites assigned to the corresponding combined category. Percentages were calculated relative to all cells exhibiting periplasmic expansion. Values represent mean ± SD across *n* independent experiments.

| **Condition** | **Genotype** | **Site of PE** | **Mean %** | **SD** | ***n*** |
|---|---|---|---|---|---|
| Sudden starvation | Δ*wecG* | Bipolar + nonpolar | 0.0 | 0.0 | 3 |
| Sudden starvation | Δ*wecG* | Bipolar | 97.3 | 2.4 | 3 |
| Sudden starvation | Δ*wecG* | Old pole + nonpolar | 0.0 | 0.0 | 3 |
| Sudden starvation | Δ*wecG* | Old pole | 0.0 | 0.0 | 3 |
| Sudden starvation | Δ*wecG* | Nonpolar | 0.0 | 0.0 | 3 |
| Sudden starvation | Δ*wecG* | New pole + onpolar | 0.0 | 0.0 | 3 |
| Sudden starvation | Δ*wecG* | New pole | 2.7 | 2.4 | 3 |
| Sudden starvation | Δ*wecE* | Bipolar + nonpolar | 0.0 | 0.0 | 3 |
| Sudden starvation | Δ*wecE* | Bipolar | 99.1 | 1.5 | 3 |
| Sudden starvation | Δ*wecE* | Old pole + nonpolar | 0.0 | 0.0 | 3 |
| Sudden starvation | Δ*wecE* | Old pole | 0.0 | 0.0 | 3 |
| Sudden starvation | Δ*wecE* | Nonpolar | 0.0 | 0.0 | 3 |
| Sudden starvation | Δ*wecE* | New pole + nonpolar | 0.0 | 0.0 | 3 |
| Sudden starvation | Δ*wecE* | New pole | 0.9 | 1.5 | 3 |
| Sudden starvation | Δ*wecF* | Bipolar + nonpolar | 0.7 | 1.2 | 3 |
| Sudden starvation | Δ*wecF* | Bipolar | 91.3 | 9.5 | 3 |
| Sudden starvation | Δ*wecF* | Old pole + nonpolar | 0.0 | 0.0 | 3 |
| Sudden starvation | Δ*wecF* | Old pole | 2.6 | 4.5 | 3 |
| Sudden starvation | Δ*wecF* | Nonpolar | 0.0 | 0.0 | 3 |
| Sudden starvation | Δ*wecF* | New pole + nonpolar | 0.0 | 0.0 | 3 |
| Sudden starvation | Δ*wecF* | New pole | 5.4 | 5.5 | 3 |
| Ciprofloxacin | Δ*wecG* | Bipolar + nonpolar | 9.2 | 6.4 | 3 |
| Ciprofloxacin | Δ*wecG* | Bipolar | 55.1 | 10.3 | 3 |
| Ciprofloxacin | Δ*wecG* | Old pole + nonpolar | 0.0 | 0.0 | 3 |
| Ciprofloxacin | Δ*wecG* | Old pole | 0.0 | 0.0 | 3 |
| Ciprofloxacin | Δ*wecG* | Nonpolar | 0.0 | 0.0 | 3 |
| Ciprofloxacin | Δ*wecG* | New pole + nonpolar | 3.3 | 3.0 | 3 |
| Ciprofloxacin | Δ*wecG* | New pole | 32.4 | 13.9 | 3 |
| Ciprofloxacin | Δ*wecE* | Bipolar + nonpolar | 9.8 | 11.9 | 3 |
| Ciprofloxacin | Δ*wecE* | Bipolar | 44.9 | 14.3 | 3 |
| Ciprofloxacin | Δ*wecE* | Old pole + nonpolar | 0.0 | 0.0 | 3 |
| Ciprofloxacin | Δ*wecE* | Old pole | 2.4 | 2.1 | 3 |
| Ciprofloxacin | Δ*wecE* | Nonpolar | 1.3 | 2.2 | 3 |
| Ciprofloxacin | Δ*wecE* | New pole + nonpolar | 7.3 | 4.0 | 3 |
| Ciprofloxacin | Δ*wecE* | New pole | 34.2 | 13.7 | 3 |
| Ciprofloxacin | Δ*wecF* | Bipolar + nonpolar | 7.3 | 9.6 | 3 |
| Ciprofloxacin | Δ*wecF* | Bipolar | 47.4 | 7.3 | 3 |
| Ciprofloxacin | Δ*wecF* | Old pole + nonpolar | 0.0 | 0.0 | 3 |
| Ciprofloxacin | Δ*wecF* | Old pole | 0.0 | 0.0 | 3 |
| Ciprofloxacin | Δ*wecF* | Nonpolar | 1.9 | 3.3 | 3 |
| Ciprofloxacin | Δ*wecF* | New pole + nonpolar | 4.8 | 4.3 | 3 |
| Ciprofloxacin | Δ*wecF* | New pole | 38.7 | 10.7 | 3 |
| Globomycin | Δ*wecG* | Bipolar + nonpolar | 0.5 | 0.8 | 3 |
| Globomycin | Δ*wecG* | Bipolar | 11.6 | 8.1 | 3 |
| Globomycin | Δ*wecG* | Old pole + nonpolar | 5.2 | 4.1 | 3 |
| Globomycin | Δ*wecG* | Old pole | 81.9 | 4.7 | 3 |
| Globomycin | Δ*wecG* | Nonpolar | 0.0 | 0.0 | 3 |
| Globomycin | Δ*wecG* | New pole + nonpolar | 0.0 | 0.0 | 3 |
| Globomycin | Δ*wecG* | New pole | 0.8 | 1.4 | 3 |
| Globomycin | Δ*wecE* | Bipolar + nonpolar | 0.9 | 1.5 | 3 |
| Globomycin | Δ*wecE* | Bipolar | 15.7 | 1.0 | 3 |
| Globomycin | Δ*wecE* | Old pole + nonpolar | 10.3 | 2.1 | 3 |
| Globomycin | Δ*wecE* | Old pole | 73.1 | 0.8 | 3 |
| Globomycin | Δ*wecE* | Nonpolar | 0.0 | 0.0 | 3 |
| Globomycin | Δ*wecE* | New pole + nonpolar | 0.0 | 0.0 | 3 |
| Globomycin | Δ*wecE* | New pole | 0.0 | 0.0 | 3 |
| Globomycin | Δ*wecF* | Bipolar + nonpolar | 2.6 | 2.4 | 3 |
| Globomycin | Δ*wecF* | Bipolar | 8.2 | 1.2 | 3 |
| Globomycin | Δ*wecF* | Old pole + nonpolar | 11.5 | 6.3 | 3 |
| Globomycin | Δ*wecF* | Old pole | 75.8 | 6.1 | 3 |
| Globomycin | Δ*wecF* | Nonpolar | 0.8 | 1.4 | 3 |
| Globomycin | Δ*wecF* | New pole + nonpolar | 0.5 | 0.9 | 3 |
| Globomycin | Δ*wecF* | New pole | 0.5 | 0.9 | 3 |
| Mitomycin C | Δ*wecG* | Bipolar + nonpolar | 58.8 | 52.8 | 2 |
| Mitomycin C | Δ*wecG* | Bipolar | 3.6 | 5.1 | 2 |
| Mitomycin C | Δ*wecG* | Old pole + nonpolar | 3.6 | 5.1 | 2 |
| Mitomycin C | Δ*wecG* | Old pole | 0.0 | 0.0 | 2 |
| Mitomycin C | Δ*wecG* | Nonpolar | 19.8 | 22.5 | 2 |
| Mitomycin C | Δ*wecG* | New pole + nonpolar | 8.9 | 12.6 | 2 |
| Mitomycin C | Δ*wecG* | New pole | 5.4 | 7.6 | 2 |
| Mitomycin C | Δ*wecE* | Bipolar + nonpolar | 25.5 | 3.2 | 3 |
| Mitomycin C | Δ*wecE* | Bipolar | 8.8 | 4.8 | 3 |
| Mitomycin C | Δ*wecE* | Old pole + nonpolar | 8.0 | 7.3 | 3 |
| Mitomycin C | Δ*wecE* | Old pole | 2.2 | 3.7 | 3 |
| Mitomycin C | Δ*wecE* | Nonpolar | 35.6 | 17.6 | 3 |
| Mitomycin C | Δ*wecE* | New pole + nonpolar | 12.5 | 6.2 | 3 |
| Mitomycin C | Δ*wecE* | New pole | 7.5 | 2.1 | 3 |
| Mitomycin C | Δ*wecF* | Bipolar + nonpolar | 42.8 | 9.3 | 3 |
| Mitomycin C | Δ*wecF* | Bipolar | 16.9 | 11.7 | 3 |
| Mitomycin C | Δ*wecF* | Old pole + nonpolar | 5.5 | 5.1 | 3 |
| Mitomycin C | Δ*wecF* | Old pole | 0.0 | 0.0 | 3 |
| Mitomycin C | Δ*wecF* | Nonpolar | 10.5 | 9.1 | 3 |
| Mitomycin C | Δ*wecF* | New pole + nonpolar | 16.0 | 6.3 | 3 |
| Mitomycin C | Δ*wecF* | New pole | 8.4 | 7.8 | 3 |

**Supplementary Table 8:** Effects of ECA pathway mutations on the spatial localization of periplasmic expansion. Mean percentage of Δ*waaL* and Δ*wzzE* cells exhibiting each indicated pattern of periplasmic expansion following sudden starvation, ciprofloxacin, globomycin, or mitomycin C treatment. Localization categories are mutually exclusive, with cells exhibiting expansion at multiple sites assigned to the corresponding combined category. Polar expansion was classified as occurring at one or both poles without distinguishing new and old poles. Percentages were calculated relative to all cells exhibiting periplasmic expansion. Values represent mean ± SD across *n* independent experiments.

| **Condition** | **Genotype** | **Site of PE** | **Mean %** | **SD** | ***n*** |
|---|---|---|---|---|---|
| Sudden starvation | Δ*waaL* | Bipolar + nonpolar | 0.0 | 0.0 | 3 |
| Sudden starvation | Δ*waaL* | Bipolar | 7.8 | 2.7 | 3 |
| Sudden starvation | Δ*waaL* | One pole + nonpolar | 0.0 | 0.0 | 3 |
| Sudden starvation | Δ*waaL* | One pole | 90.4 | 4.5 | 3 |
| Sudden starvation | Δ*waaL* | Nonpolar | 1.8 | 1.8 | 3 |
| Sudden starvation | Δ*wzzE* | Bipolar + nonpolar | 0.0 | 0.0 | 3 |
| Sudden starvation | Δ*wzzE* | Bipolar | 4.3 | 3.7 | 3 |
| Sudden starvation | Δ*wzzE* | One pole + nonpolar | 0.0 | 0.0 | 3 |
| Sudden starvation | Δ*wzzE* | One pole | 94.8 | 3.4 | 3 |
| Sudden starvation | Δ*wzzE* | Nonpolar | 0.9 | 0.8 | 3 |
| Ciprofloxacin | Δ*waaL* | Bipolar + nonpolar | 0.0 | 0.0 | 3 |
| Ciprofloxacin | Δ*waaL* | Bipolar | 4.7 | 1.6 | 3 |
| Ciprofloxacin | Δ*waaL* | One pole + nonpolar | 3.5 | 0.8 | 3 |
| Ciprofloxacin | Δ*waaL* | One pole | 81.7 | 2.1 | 3 |
| Ciprofloxacin | Δ*waaL* | Nonpolar | 10.0 | 3.6 | 3 |
| Ciprofloxacin | Δ*wzzE* | Bipolar + nonpolar | 1.3 | 2.3 | 3 |
| Ciprofloxacin | Δ*wzzE* | Bipolar | 13.5 | 8.2 | 3 |
| Ciprofloxacin | Δ*wzzE* | One pole + nonpolar | 2.4 | 0.4 | 3 |
| Ciprofloxacin | Δ*wzzE* | One pole | 73.6 | 7.7 | 3 |
| Ciprofloxacin | Δ*wzzE* | Nonpolar | 9.2 | 4.7 | 3 |
| Globomycin | Δ*waaL* | Bipolar + nonpolar | 0.0 | 0.0 | 3 |
| Globomycin | Δ*waaL* | Bipolar | 0.3 | 0.6 | 3 |
| Globomycin | Δ*waaL* | One pole + nonpolar | 0.5 | 0.8 | 3 |
| Globomycin | Δ*waaL* | One pole | 82.7 | 6.9 | 3 |
| Globomycin | Δ*waaL* | Nonpolar | 16.5 | 7.5 | 3 |
| Globomycin | Δ*wzzE* | Bipolar + nonpolar | 0.0 | 0.0 | 3 |
| Globomycin | Δ*wzzE* | Bipolar | 2.5 | 1.2 | 3 |
| Globomycin | Δ*wzzE* | One pole + nonpolar | 0.8 | 1.3 | 3 |
| Globomycin | Δ*wzzE* | One pole | 83.8 | 5.0 | 3 |
| Globomycin | Δ*wzzE* | nonpolar | 12.9 | 4.6 | 3 |
| Mitomycin C | Δ*waaL* | Bipolar + nonpolar | 0.0 | 0.0 | 3 |
| Mitomycin C | Δ*waaL* | Bipolar | 0.0 | 0.0 | 3 |
| Mitomycin C | Δ*waaL* | One pole + nonpolar | 11.0 | 9.8 | 3 |
| Mitomycin C | Δ*waaL* | One pole | 2.4 | 4.1 | 3 |
| Mitomycin C | Δ*waaL* | nonpolar | 86.6 | 5.9 | 3 |
| Mitomycin C | Δ*wzzE* | Bipolar + nonpolar | 3.9 | 4.2 | 3 |
| Mitomycin C | Δ*wzzE* | Bipolar | 2.8 | 4.8 | 3 |
| Mitomycin C | Δ*wzzE* | One pole + nonpolar | 19.1 | 7.3 | 3 |
| Mitomycin C | Δ*wzzE* | One pole | 7.2 | 6.7 | 3 |
| Mitomycin C | Δ*wzzE* | Nonpolar | 67.0 | 7.6 | 3 |

**Supplementary Table 9:** Localization of periplasmic expansion in Δ***wecA* cells following division inhibition.** Mean percentage of Δ*wecA* cells exhibiting each indicated pattern of periplasmic expansion following cephalexin pretreatment and subsequent sudden starvation, ciprofloxacin, globomycin, or mitomycin C treatment. Localization categories are mutually exclusive, with cells exhibiting expansion at multiple sites assigned to the corresponding combined category. Polar expansion was classified as occurring at one or both poles without distinguishing new and old poles. Percentages were calculated relative to all cells exhibiting periplasmic expansion. Values represent mean ± SD across *n* independent experiments.

| **Condition** | **Genotype** | **Site of PE** | **Mean %** | **SD** | ***n*** |
|---|---|---|---|---|---|
| Sudden starvation + cephalexin | Δ*wecA* | Bipolar + nonpolar | 30.5 | 6.5 | 3 |
| Sudden starvation + cephalexin | Δ*wecA* | Bipolar | 19.6 | 6.3 | 3 |
| Sudden starvation + cephalexin | Δ*wecA* | One pole + nonpolar | 31.5 | 5.8 | 3 |
| Sudden starvation + cephalexin | Δ*wecA* | One pole | 7.0 | 4.9 | 3 |
| Sudden starvation + cephalexin | Δ*wecA* | Nonpolar | 11.4 | 3.3 | 3 |
| Ciprofloxacin + cephalexin | Δ*wecA* | Bipolar + nonpolar | 36.5 | 8.7 | 3 |
| Ciprofloxacin + cephalexin | Δ*wecA* | Bipolar | 2.3 | 0.9 | 3 |
| Ciprofloxacin + cephalexin | Δ*wecA* | One pole + nonpolar | 28.0 | 6.2 | 3 |
| Ciprofloxacin + cephalexin | Δ*wecA* | One pole | 16.0 | 10.6 | 3 |
| Ciprofloxacin + cephalexin | Δ*wecA* | Nonpolar | 17.1 | 5.5 | 3 |
| Globomycin + cephalexin | Δ*wecA* | Bipolar + nonpolar | 7.7 | 13.3 | 3 |
| Globomycin + cephalexin | Δ*wecA* | Bipolar | 65.0 | 4.7 | 3 |
| Globomycin + cephalexin | Δ*wecA* | One pole + nonpolar | 4.5 | 4.7 | 3 |
| Globomycin + cephalexin | Δ*wecA* | One pole | 15.8 | 8.2 | 3 |
| Globomycin + cephalexin | Δ*wecA* | Nonpolar | 7.1 | 6.3 | 3 |
| Mitomycin C + cephalexin | Δ*wecA* | Bipolar + nonpolar | 19.2 | 6.3 | 3 |
| Mitomycin C + cephalexin | Δ*wecA* | Bipolar | 7.5 | 4.3 | 3 |
| Mitomycin C + cephalexin | Δ*wecA* | One pole + nonpolar | 40.8 | 29.6 | 3 |
| Mitomycin C + cephalexin | Δ*wecA* | One pole | 2.5 | 4.3 | 3 |
| Mitomycin C + cephalexin | Δ*wecA* | Nonpolar | 30.0 | 26.5 | 3 |

**Supplementary Table 10:** Localization of periplasmic expansion in Δ***waaL*** Δ***wzzE* cells following division inhibition.** Mean percentage of Δ*waaL* Δ*wzzE* cells exhibiting each indicated pattern of periplasmic expansion following cephalexin pretreatment and subsequent sudden starvation, ciprofloxacin, globomycin, or mitomycin C treatment. Localization categories are mutually exclusive, with cells exhibiting expansion at multiple sites assigned to the corresponding combined category. Polar expansion was classified as occurring at one or both poles without distinguishing new and old poles. Percentages were calculated relative to all cells exhibiting periplasmic expansion. Values represent mean ± SD across *n* independent experiments.

| **Condition** | **Genotype** | **Site of PE** | **Mean %** | **SD** | ***n*** |
|---|---|---|---|---|---|
| Sudden starvation + cephalexin | Δ*waaL* Δ*wzzE* | Bipolar + nonpolar | 0.7 | 1.0 | 3 |
| Sudden starvation + cephalexin | Δ*waaL* Δ*wzzE* | Bipolar | 0.7 | 1.0 | 3 |
| Sudden starvation + cephalexin | Δ*waaL* Δ*wzzE* | One pole + nonpolar | 1.4 | 2.0 | 3 |
| Sudden starvation + cephalexin | Δ*waaL* Δ*wzzE* | One pole | 13.5 | 7.0 | 3 |
| Sudden starvation + cephalexin | Δ*waaL* Δ*wzzE* | Nonpolar | 83.6 | 3.0 | 3 |
| Ciprofloxacin + cephalexin | Δ*waaL* Δ*wzzE* | Bipolar + nonpolar | 5.7 | 2.6 | 3 |
| Ciprofloxacin + cephalexin | Δ*waaL* Δ*wzzE* | Bipolar | 0.0 | 0.0 | 3 |
| Ciprofloxacin + cephalexin | Δ*waaL* Δ*wzzE* | One pole + nonpolar | 40.7 | 20.4 | 3 |
| Ciprofloxacin + cephalexin | Δ*waaL* Δ*wzzE* | One pole | 5.7 | 2.6 | 3 |
| Ciprofloxacin + cephalexin | Δ*waaL* Δ*wzzE* | Nonpolar | 47.9 | 17.1 | 3 |
| Globomycin + cephalexin | Δ*waaL* Δ*wzzE* | Bipolar + nonpolar | 5.0 | 8.9 | 3 |
| Globomycin + cephalexin | Δ*waaL* Δ*wzzE* | Bipolar | 24.1 | 20.9 | 3 |
| Globomycin + cephalexin | Δ*waaL* Δ*wzzE* | One pole + nonpolar | 7.0 | 3.3 | 3 |
| Globomycin + cephalexin | Δ*waaL* Δ*wzzE* | One pole | 39.4 | 14.3 | 3 |
| Globomycin + cephalexin | Δ*waaL* Δ*wzzE* | Nonpolar | 24.5 | 15.4 | 3 |
| Mitomycin C + cephalexin | Δ*waaL* Δ*wzzE* | Bipolar + nonpolar | 0.0 | 0.0 | 3 |
| Mitomycin C + cephalexin | Δ*waaL* Δ*wzzE* | Bipolar | 0.0 | 0.0 | 3 |
| Mitomycin C + cephalexin | Δ*waaL* Δ*wzzE* | One pole + nonpolar | 2.6 | 4.4 | 3 |
| Mitomycin C + cephalexin | Δ*waaL* Δ*wzzE* | One pole | 0.0 | 0.0 | 3 |
| Mitomycin C + cephalexin | Δ*waaL* Δ*wzzE* | Nonpolar | 97.4 | 4.4 | 3 |

**Supplementary Table 11:** Bacterial strains and plasmids used in this study.

| **Strain** | **Parent** | **Genotype** | **Plasmid** | **Source/reference** |
|---|---|---|---|---|
| AMB11 | MG1655 | WT |  | Levin laboratory |
| CSW1128 | MG1655 | attHK::p<sub>Lac</sub>-dsbA<sub>SS</sub>-mCherry | pZS21-GFP | <sup>42</sup> |
| EAM661 | MG1655 | *lpp::kan* |  | This work |
| PAL4407 | BW25113 | *ldtA::frt, ldtB::frt, ldtC::frt, ldtD::frt, ldtE::frt, ldtF::frt* |  | <sup>56</sup> |
| AMB695 | MG1655 | *wecA::frt* |  | <sup>57</sup> |
| AMB582 | MG1655 | *waaL::frt* |  | <sup>57</sup> |
| AMB590 | MG1655 | *wzzE::frt* |  | <sup>57</sup> |
| AMB593 | MG1655 | *waaL::frt, wzzE::frt* |  | <sup>57</sup> |
| AMB221 | MG1655 | *wecE::kan* |  | This work |
| AMB230 | MG1655 | *wecD::kan* |  | This work |
| AMB215 | MG1655 | *wecG::kan* |  | This work |
| AMB226 | MG1655 | *wecF::kan* |  | This work |
| AMB775 | AMB695 | *wecA::frt* | pDSW204 | This work |
| AMB777 | AMB695 | *wecA::frt,* p<sub>Trc</sub>-*wecA* | pDSW204-p<sub>Trc</sub>-*wecA* | This work |

## Supplementary Figures

**Figure S1:**
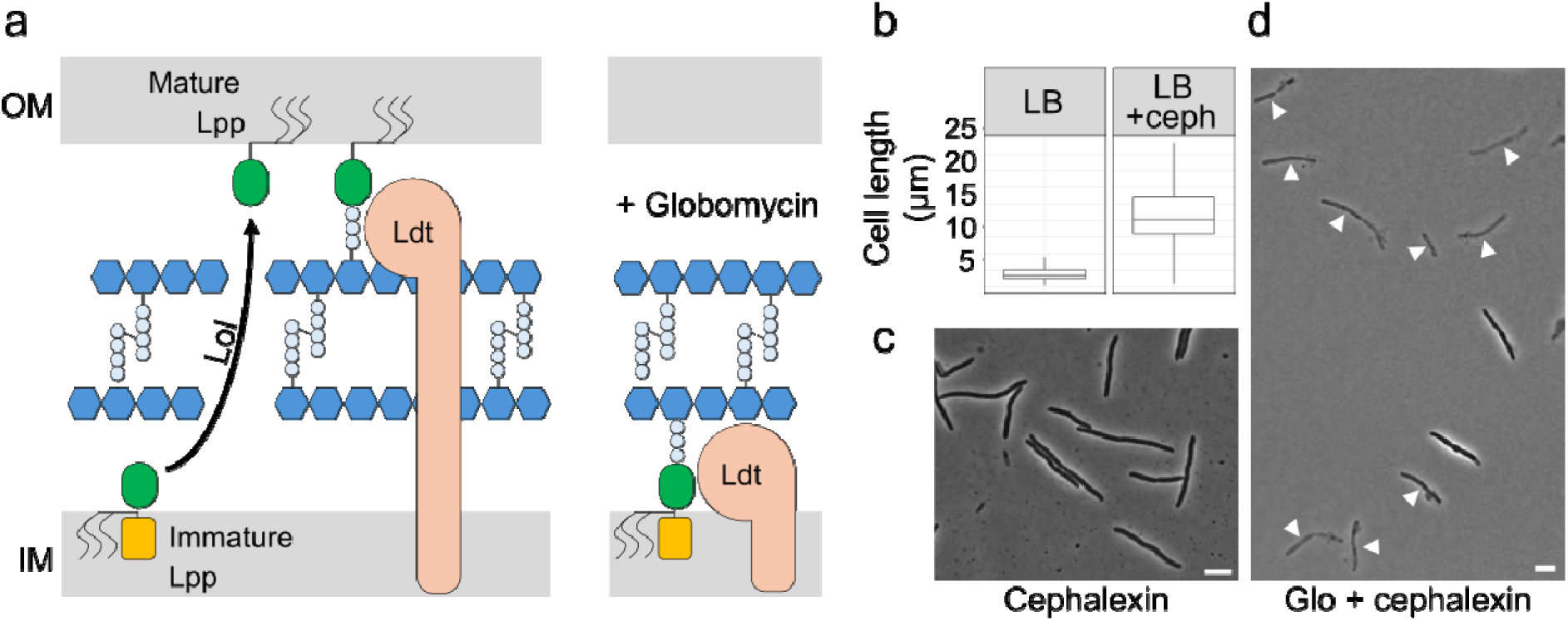
Globomycin-mediated disruption of Lpp trafficking alters the localization of periplasmic expansion. **a**, Schematic illustrating Lpp maturation and crosslinking to peptidoglycan under untreated conditions (left) and following globomycin treatment (right). Globomycin inhibits Lpp processing and trafficking by the Lol system, resulting in retention of immature Lpp at the inner membrane (IM) where L,D-transpeptidases (Ldt) form aberrant crosslinks with peptidoglycan. **b**, Cell lengths of exponentially growing wild-type (WT) cells before (LB) and after (LB+ceph) 1 h of cephalexin treatment. Boxplots indicate the median (center line), interquartile range (IQR, box), and values within 1.5 times the IQR (whiskers). **c**, Representative phase-contrast image of WT cells following cephalexin treatment in LB medium. **d**, Representative phase-contrast image of WT cells following combined globomycin and cephalexin treatment (Glo + cephalexin). White arrowheads indicate lysed cells. Scale bars, 5 µm (**c,d**).

**Figure S2:**
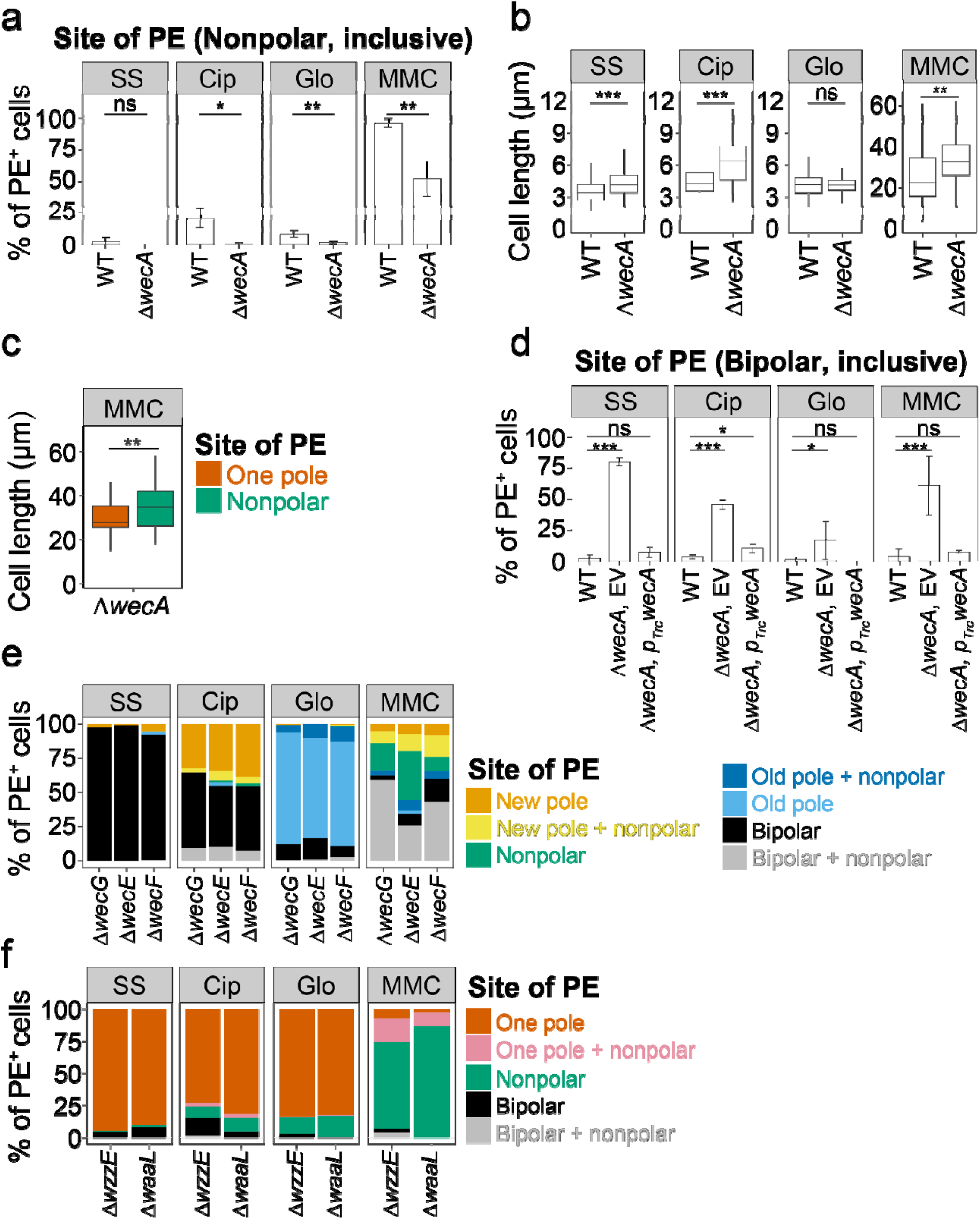
ECA biosynthesis influences the localization of periplasmic expansion. **a**, Percentage of wild-type (WT) and Δ*wecA* cells exhibiting nonpolar periplasmic expansion (PE), either exclusively or in combination with polar expansion, following sudden starvation (SS), ciprofloxacin (Cip), globomycin (Glo), or mitomycin C (MMC) treatment. Bars indicate mean ± SD. Statistical significance was assessed using a Welch’s *t*-test; *, *p*<0.05; **, *p*<0.01; ns, not significant. **b**, Cell lengths of WT and Δ*wecA* cells following the indicated treatments. Boxplots show the median (center line), IQR (box), and values within 1.5 times the IQR (whiskers). Statistical significance was assessed using a linear mixed-effects model with experimental replicate as a random effect; **, *p*<0.01; ***, *p*<0.001; ns, not significant (*p*≥0.05). **c,** Cell lengths of Δ*wecA* cells exhibiting each mutually exclusive PE localization pattern following mitomycin C treatment. Boxplots and statistical significance are defined as in (**b**). **d,** Percentage of cells exhibiting bipolar periplasmic expansion, with or without additional nonpolar expansion, in WT cells, Δ*wecA* cells carrying an empty vector (EV), and Δ*wecA* cells complemented with plasmid-borne *wecA* (pTrc-*wecA*). Bars indicate mean ± SD. Statistical significance relative to WT was assessed using a binomial generalized linear model (GLM) on cell counts followed by Dunnett’s multiple-comparison test; *, *p*<0.05; ***, *p*<0.001; ns, not significant. **e**, Localization of periplasmic expansion in Δ*wecG*, Δ*wecE*, and Δ*wecF* mutants following the indicated treatments. Stacked bars show the mean percentage of PE-positive (PE^+^) cells exhibiting each mutually exclusive localization pattern. **f,** Localization of periplasmic expansion in Δ*wzzE* and Δ*waaL* mutants following the indicated treatments. Stacked bars show the mean percentage of PE^+^ cells exhibiting each mutually exclusive localization pattern.

**Figure S3:**
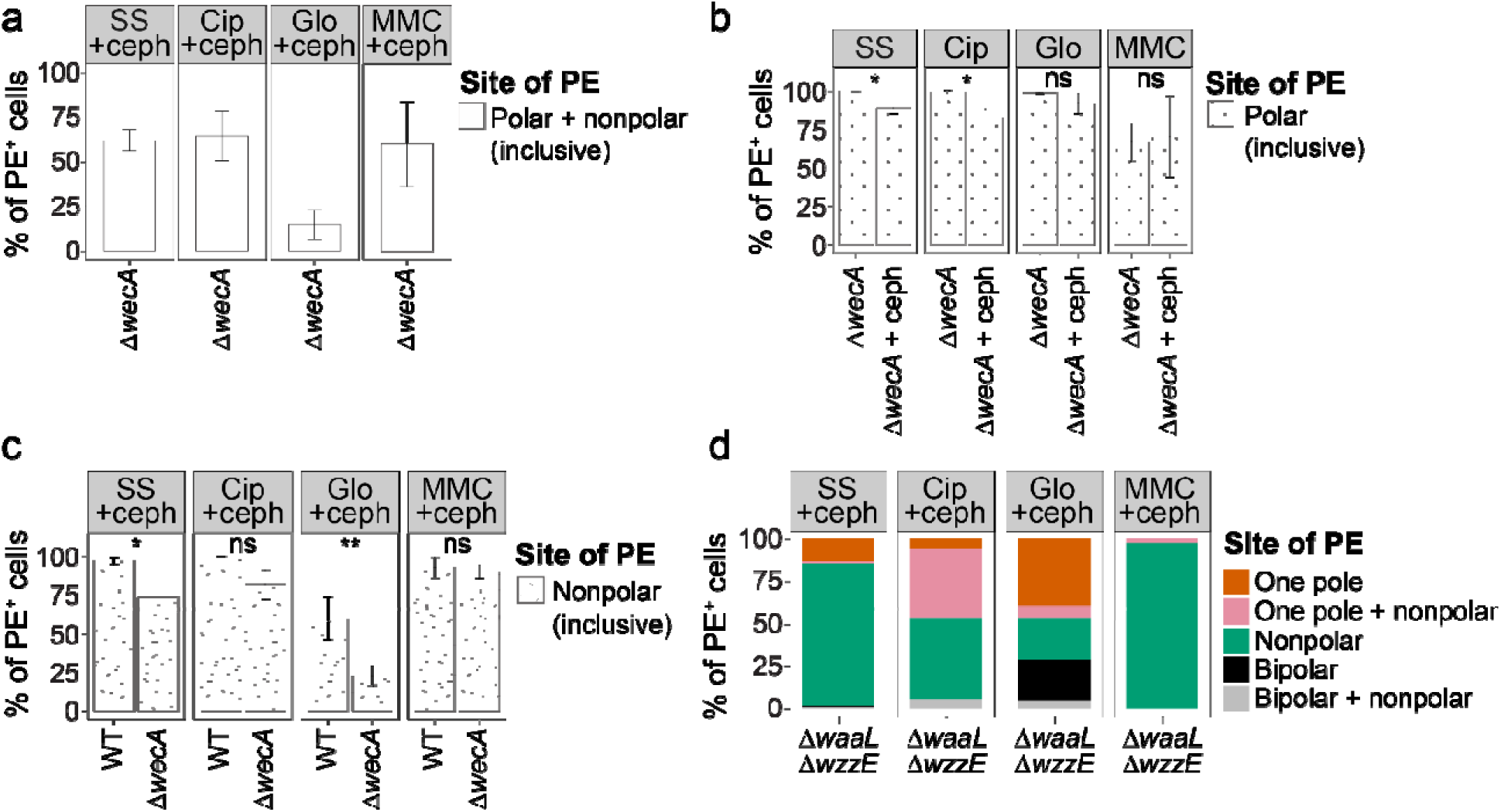
Polar and nonpolar periplasmic expansion are separately regulated during envelope aging. **a**, Percentage of cephalexin pretreated Δ*wecA* cells exhibiting both polar and nonpolar periplasmic expansion (PE) following sudden starvation (SS+ceph), ciprofloxacin (Cip+ceph), globomycin (Glo+ceph), or mitomycin C (MMC+ceph) treatment, with cephalexin maintained throughout treatment. Polar + nonpolar expansion is inclusive of any form of expansion in which both phenotypes are present in the same cell. Bars indicate mean ± SD. **b**, Percentage of Δ*wecA* cells, with or without cephalexin pretreatment, exhibiting polar periplasmic expansion following the indicated treatments. Polar expansion is inclusive of any form of polar expansion, either exclusively or in combination with nonpolar expansion. Bars indicate mean ± SD. Statistical significance was assessed using a Welch’s *t*-test; *, *p*<0.05; ns, not significant. **c**, Percentage of cephalexin pretreated wild-type (WT) and Δ*wecA* cells exhibiting nonpolar periplasmic expansion following the indicated treatments. Nonpolar expansion is inclusive of any form of nonpolar expansion, either exclusively or in combination with polar expansion. Bars indicate mean ± SD. Statistical significance was assessed using a Welch’s *t*-test; ns, not significant. **d**, Localization of periplasmic expansion in cephalexin pretreated Δ*waaL* Δ*wzzE* cells following the indicated treatments. Stacked bars show the mean percentage of PE^+^ cells exhibiting each mutually exclusive localization pattern.

